# EM-rePAINT maps endogenous proteins onto cellular ultrastructure by correlating DNA-PAINT and electron microscopy

**DOI:** 10.64898/2026.12.17.774868

**Authors:** Giovanni de Nola, Rebecca T. Perelman, Sandra Währisch, Juan E. Sandoval-Granados, Henri Niskanen, Ida Stöppelkamp, Rene Buschow, Maria Ericsson, Jens Wohlmann, Thorsten Mielke, Denes Hnisz, George M. Church, Abigail Lytton-Jean, Johannes Stein

## Abstract

Electron microscopy (EM) resolves subcellular architecture with nanometer resolution, but precise localization of multiple endogenous proteins remains a significant challenge. Here, we introduce EM-rePAINT, bringing DNA-PAINT’s single-protein-scale localization and sequential multiplexing capabilities to cellular correlative light and electron microscopy (CLEM). By correlating multiplexed DNA-PAINT with EM of the same semithin Tokuyasu cryosection, we demonstrate five-target imaging and ∼30 nm registration accuracy. This enables direct mapping of the nuclear speckle marker SC35 to EM-defined interchromatin granule clusters. In the nucleolus, EM-rePAINT distinguishes antibody accessibility artifacts from underlying protein distributions. Following RNA polymerase I inhibition, EM-rePAINT reveals a previously uncharacterized nucleolin-enriched, electron-dense layer surrounding the granular component. EM-rePAINT thus enables multiplexed mapping of endogenous proteins onto cellular ultrastructure with nanometer spatial precision.

## Background

Electron microscopy (EM) has been fundamental to defining cellular architecture, resolving membrane ultrastructure, chromatin organization and the morphology of subcellular compartments^1^. Today, it remains the benchmark for ultrastructural characterization.

A long-standing challenge, however, has been assigning molecular identity to EM-resolved ultrastructure with comparable spatial precision and high multiplexing capacity. While immunogold labeling^2,3^ enables direct molecular localization within electron micrographs, multiplexing remains limited and antigen accessibility can constrain labeling density^4^. Correlative light and electron microscopy (CLEM)^5–10^ partially addresses these limitations by linking fluorescence-based molecular identification to EM-resolved ultrastructure. Super-resolution microscopy^11–13^ has substantially narrowed the resolution gap, enabling molecular distributions to be mapped onto ultrastructure at tens-of-nanometers resolution^14–17^ (Supplementary Note 1 and Supplementary Table 1). Nevertheless, combining single-protein-scale localization, high multiplexing and ultrastructural preservation within the same biological specimen remains challenging.

A less widely recognized limitation is that antibody-based labeling can confound molecular abundance with probe accessibility. In densely packed compartments, restricted antibody penetration and epitope masking can generate apparent exclusion zones or peripheral enrichment that do not reflect true molecular organization, while genetic tagging may alter protein partitioning^18,19^. Direct correlation of endogenous protein distributions with an independent EM-defined structural reference could establish a standard for distinguishing the underlying molecular organization from labeling artifacts.

Among super-resolution approaches, DNA-PAINT^20,21^ (DNA-Points Accumulation for Imaging in Nanoscale Topography) is particularly well suited to this goal. Transient binding of fluorescent imager strands to target-bound DNA docking strands enables localization at the single-protein scale^22,23^, while Exchange-PAINT allows sequential imaging of many molecular targets^24–27^. Despite its broad capabilities (Supplementary Note 1 and Supplementary Table 2), DNA-PAINT has not previously been integrated with cellular EM to provide highly multiplexed, single-protein-scale molecular maps within ultrastructurally defined cellular compartments. While DNA-PAINT has been correlated with transmission EM (TEM) for nanoparticle characterization^28^, developing a correlative workflow for cellular environments presents additional challenges. A major obstacle is DNA-PAINT’s reliance on the free diffusion of imager strands to their docking sites^21^. Conventional resin embedding restricts this access, whereas pre-embedding labeling often requires permeabilization, creating a trade-off between probe accessibility and ultrastructural preservation^29^.

Our recently developed approach, tomographic and kinetically enhanced DNA-PAINT (tkPAINT)^30^, addresses this trade-off by performing DNA-PAINT on hydrated Tokuyasu cryosections^31^. Physical sectioning exposes intracellular targets to antibodies and imager strands without requiring permeabilization of intact cells or tissues, enabling multiplexed imaging of endogenous proteins with nanometer localization precision while preserving cellular ultrastructure. This combination makes tkPAINT particularly well-suited for integration with EM, where its high localization precision can be directly mapped onto nanoscale cellular architecture.

Here, we introduce EM-rePAINT (Electron Microscopy registered with Points Accumulation for Imaging in Nanoscale Topography), bringing DNA-PAINT’s single-protein-scale localization and multiplexing capabilities to cellular CLEM. EM-rePAINT combines multiplexed tkPAINT imaging of endogenous proteins with heavy metal staining, subsequent resin embedding, ultrathin resectioning and EM imaging of the same cryosection, extending established correlative workflows^32–34^ (Supplementary Note 1 and Supplementary Table 3). By registering EM images to the tkPAINT reference, EM-rePAINT achieves approximately 30 nm registration accuracy while retaining tkPAINT’s 4 nm localization precision. Moreover, serial ultrathin sectioning enables three-dimensional tracing of correlated structures through the depth of the original cryosection, demonstrating EM-rePAINT’s compatibility with volume EM^35^.

Following validation on mitochondrial and endosomal membranes, we leverage this precision to directly assign the nuclear speckle marker SC35 to EM-defined interchromatin granule clusters (IGCs). We then apply EM-rePAINT to the nucleolus, a densely packed, multiphase condensate whose fibrillar centers (FC), dense fibrillar component (DFC) and granular component (GC) are classically distinguished by EM^36^. Mapping endogenous nucleophosmin (NPM1) onto nucleolar ultrastructure revealed how restricted antibody penetration can distort apparent protein distributions, particularly following RNA polymerase I inhibition. By extending the multiplexing capabilities of EM-rePAINT to five molecular targets, we identify a nucleolin-enriched domain at the periphery of the condensed GC that correlates with increased electron density, revealing an organizational layer beyond the classical three-component description of the nucleolus.

### EM-rePAINT registers tkPAINT localizations to the ultrastructure of the same cryosection with ∼30 nm accuracy

To correlate single-protein tkPAINT imaging with cellular ultrastructure, we integrated tkPAINT^30^ with EM processing and imaging of the same cellular material (Fig. 1a and Methods), establishing a correlative workflow that preserves both molecular information and ultrastructural context. In brief, HeLa cells were fixed and pelleted, embedded in gelatin, infiltrated with sucrose, and cryosectioned at a thickness of 500 nm. Cryosections were collected on chambered cover glasses, immunolabeled, and imaged by tkPAINT. The imaged cryosections were then postfixed, stained with heavy metals using the rOTO (reduced osmium – thiocarbohydrazide – osmium) protocol^37,38^, dehydrated in a graded ethanol series and embedded in EPON resin. Ultrathin sections were then cut parallel to the plane of the original cryosection, collected on carbon-coated Formvar grids, and imaged by TEM. To register fluorescence and TEM images, we developed “rePAINTer”, a Python-based tool for manual landmark picking in both images and alignment building on concepts implemented in BigWarp^39^ (see Code Availability). A step-by-step overview of the complete EM-rePAINT workflow is provided in Supplementary Figs. 1 and 2.

**Fig. 1.**
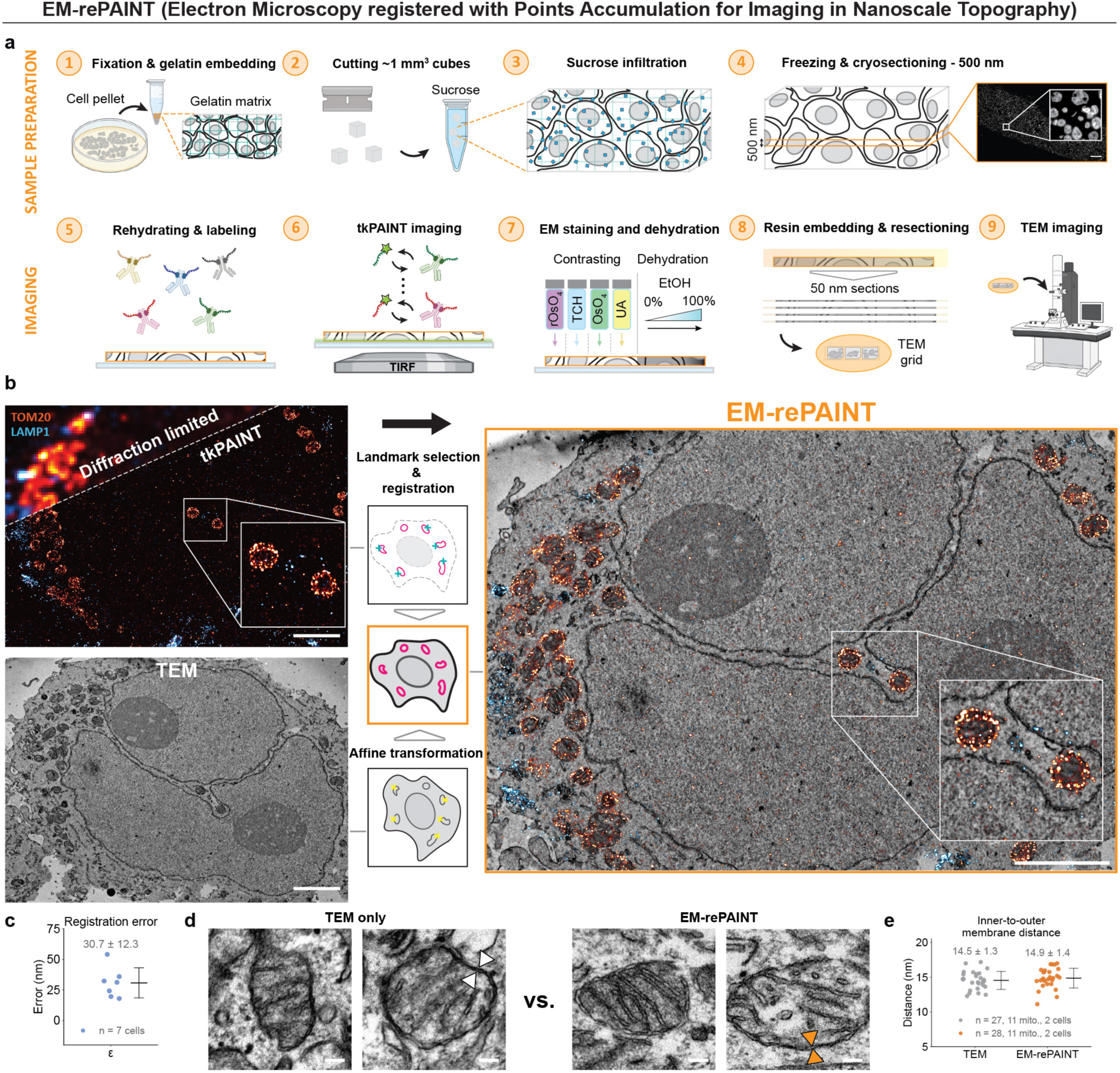
EM-rePAINT integrates single-protein localization with cellular ultrastructure. **a**, Schematic of the EM-rePAINT workflow, from fixation and Tokuyasu cryosectioning through labeling and tkPAINT imaging, followed by heavy metal staining, resin embedding, resectioning, and TEM imaging. **b,** Top left, tkPAINT imaging of TOM20 (red) and LAMP1 (cyan) and the corresponding diffraction-limited image. Bottom left, corresponding TEM micrograph of the same cell prior to registration. Right, landmark-based registration aligns the two modalities, generating an EM-rePAINT overlay that positions TOM20 localizations along the TEM-resolved mitochondrial membrane. **c,** Estimated registration accuracy ε, calculated from the agreement between independently fitted TOM20- and LAMP1-based transformations (30.7 ± 12.3 nm; mean ± s.d. of per-cell medians, n = 7 cells). **d,** Left, representative mitochondria visualized by TEM without prior tkPAINT imaging (“TEM only”). Right, representative mitochondria visualized by TEM following tkPAINT imaging (“EM-rePAINT”). **e,** Inner-to-outer mitochondrial membrane distance in TEM without (TEM; 14.5 ± 1.3 nm, n = 27) and with prior tkPAINT imaging (EM-rePAINT; 14.9 ± 1.4 nm, n = 28), from 11 mitochondria in 2 cells each. Scale bars, 5 µm in **b** (top left and right), 20 µm in **b** (bottom left), 100 nm in **d**.

**Fig. 2.**
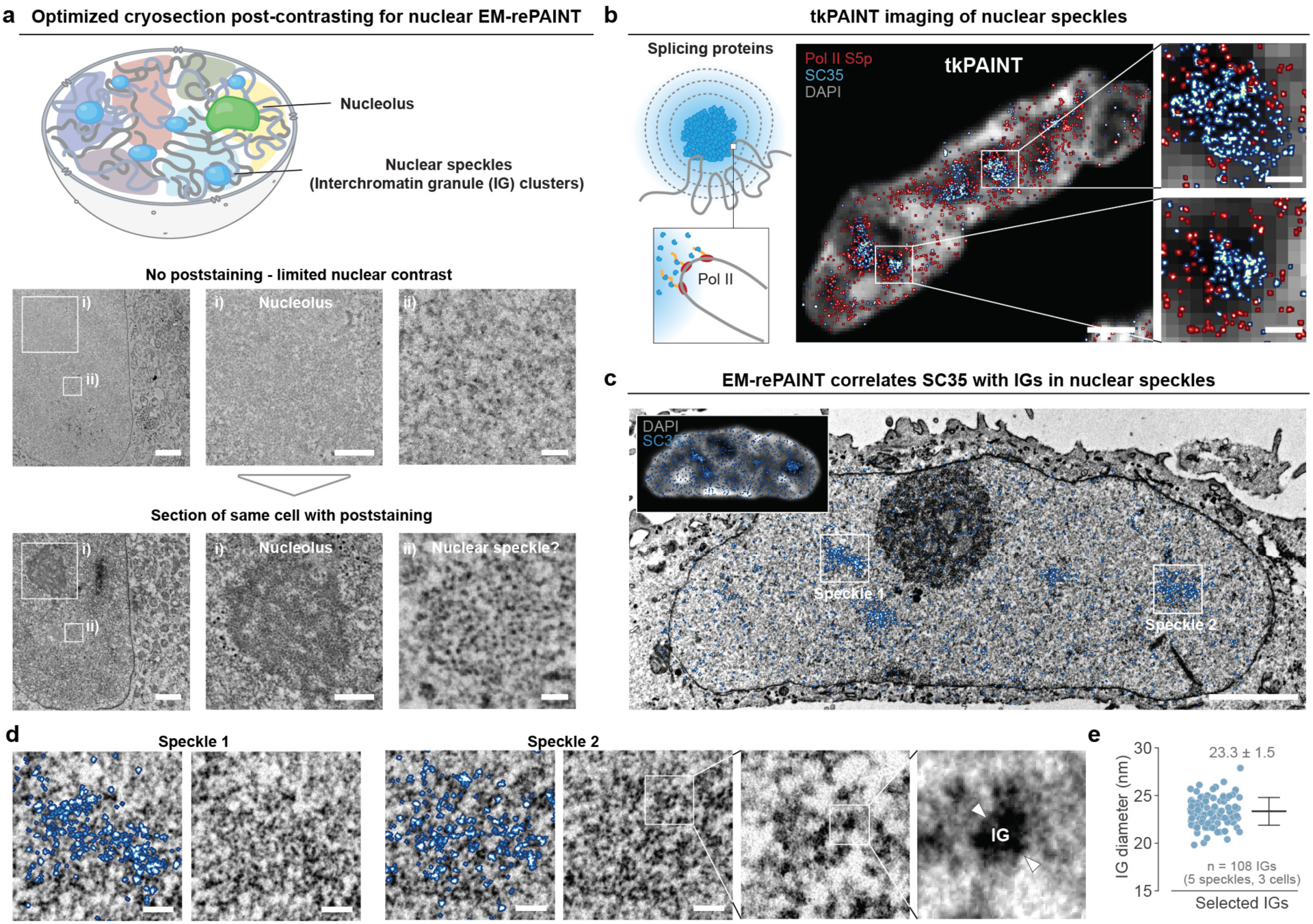
EM-rePAINT directly maps nuclear speckles to interchromatin granule clusters. **a**, Schematic of the nucleus showing distinct compartments, including chromosome territories, nucleoli, and nuclear speckles (interchromatin granule clusters). Top, the same cell without post-staining, where nuclear contrast is limited (i, ii: magnified regions). Bottom, with post-staining, where the nucleolus (i) and apparent nuclear speckles (ii) become visible. **b,** tkPAINT imaging of Pol II S5p (red), SC35 (blue) and DAPI (grey) in a nucleus, with two zoom-ins of speckles. **c,** EM-rePAINT imaging of SC35 shows localization within electron-dense regions of the TEM image corresponding to IGCs. Inset, SC35 over DAPI of the same nucleus. Boxes mark the speckles enlarged in **d**. **(d)** Speckles 1 and 2 from **c**, with and without SC35 (4,800× TEM). Right, the boxed region of speckle 2 at 23,000×; arrowheads mark an interchromatin granule (IG). **e,** Left, diameters of individual IGs measured on 11,000× TEM images of SC35-positive speckles (23.3 ± 1.5 nm, mean ± s.d.; 108 IGs from 5 speckles in 3 cells; see Supplementary Fig. 6). Right, schematic of a single IG including candidate components (splicing factors, poly(A)+ RNA, lncRNAs such as MALAT1) suggested by previous work^43,44^. Scale bars, 1 µm in **a** (nucleus), 500 nm in **a** (i), 100 nm in **a** (ii), 2 µm in **b** and **c**, 400 nm in **b** zoom-ins, 200 nm in **d**, 50 nm in the 23,000× zoom.

We first established the spatial performance of EM-rePAINT using two organelle membrane protein markers with independently recognizable ultrastructural counterparts. TOM20 provided a well-defined contour of individual mitochondria, while LAMP1 labeling delineated late endosomal and lysosomal compartments, providing an independent morphological reference for evaluating registration accuracy within the same cryosection. Across all EM-rePAINT imaging rounds, tkPAINT achieved a localization precision of 3.8 ± 0.6 nm (nearest-neighbor analysis^40^), corresponding to an approximately 10 nm resolution (full width at half maximum) and consistent with the single-antibody resolution demonstrated previously^30^. Conventional diffraction-limited rendering merged the TOM20 signal around individual mitochondria, whereas tkPAINT resolved nanoscale features along the mitochondrial periphery that could be directly matched to the membrane structures in EM (Fig. 1b).

Although the semithin cryosection itself is subject to deformation during sectioning^2^, tkPAINT records its geometry before the additional distortion introduced by resin embedding and resectioning. Using the tkPAINT image as the fixed reference therefore allows cutting-induced compression in the TEM image to be corrected, restoring the ultrastructure to the pre-embedding geometry of the cryosection. At least 20 landmarks per cell were selected on mitochondrial membranes in both images, spread across the field of view (Supplementary Note 2 and Supplementary Figs. 2 and 3). An affine transformation fitted to these landmarks corrected the anisotropic compression of the TEM image with 13-18% directional rescaling across seven cells. The correction was particularly evident in the nucleolus, where compression along the cutting direction was visibly reduced (Fig. 1b).

**Fig. 3.**
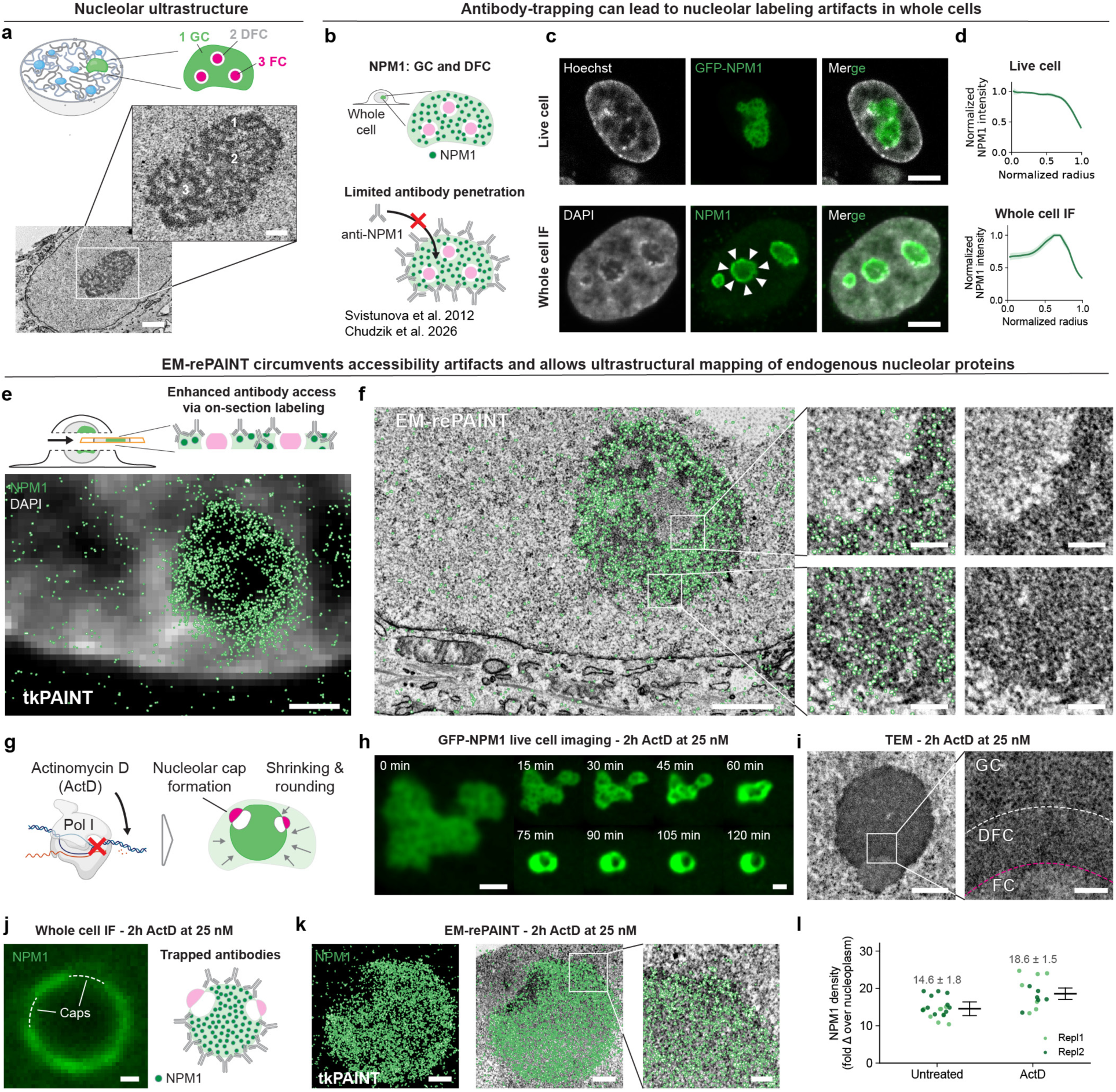
EM-rePAINT reveals endogenous protein organization within dense nucleolar ultrastructure. **a**, Schematic of nucleolar ultrastructure showing its three major compartments: 1, granular component (GC); 2, dense fibrillar component (DFC); and 3, fibrillar center (FC), with a corresponding TEM micrograph (magnified) identifying the same compartments. **b,** Schematic of NPM1 distribution across the GC (top) and of limited antibody penetration into the nucleolus (bottom). **c,** Top, whole-cell imaging of GFP-tagged NPM1 (Hoechst, NPM1 and merge). Bottom, whole-cell immunofluorescence imaging of endogenous NPM1 (DAPI, NPM1 and merge), with arrowheads marking peripheral enrichment. **d,** Radial profiles of normalized intensity against normalized radius (mean, shaded standard error; n = 6 nucleoli for GFP-tagged NPM1 and 7 for immunofluorescence NPM1). Top, GFP-tagged NPM1. Bottom, immunofluorescence NPM1. **e,** tkPAINT of NPM1 (DAPI in grey) shows NPM1 distributed across the nucleolus, consistent with GFP-tagged NPM1 in **c** and **d**. **f,** EM-rePAINT of NPM1 shows localization across the GC and DFC of the EM-defined nucleolus; two regions are magnified at right. **g,** Schematic of Actinomycin D (ActD)-mediated inhibition of RNA polymerase I (Pol I), which drives nucleolar cap formation followed by nucleolar shrinking and rounding. **h,** Time-lapse live-cell imaging of GFP-NPM1 over 2 h of 25 nM ActD treatment (0-120 min), showing nucleolar cap formation and progressive shrinking and rounding of the nucleolus. **i,** TEM of a nucleolus after 2 h of 25 nM ActD treatment, showing its shrunken, rounded morphology; magnified inset (right) with the GC, DFC and FC compartments indicated. **j,** Whole-cell immunofluorescence of endogenous NPM1 after 2 h of 25 nM ActD treatment (left), showing peripheral ring-like enrichment consistent with limited antibody penetration and no detectable signal at the caps (schematic, right; compare **b**). **k,** EM-rePAINT of NPM1 after 2 h of 25 nM ActD treatment: tkPAINT render alone (left), overlay on TEM (middle), and a magnified region (right). **l,** NPM1 density within the nucleolus (fold change over nucleoplasm mean) in untreated and 2 h ActD-treated cells, from two independent replicate experiments (Repl1, Repl2); points, individual nucleoli; error bars, mean ± s.d. of the two replicate means. Scale bars, 5 µm in **c**, 2 µm in **h**, 1 µm in **e** and **f**, 0.5 µm in **i**, **j** and **k**, 400 nm in the **a** zoom-in, 200 nm in the zoom-ins of **f**, **i** and **k**.

After registration, tkPAINT and TEM images of the same cell showed close correspondence between TOM20 localizations and mitochondrial membrane profiles across whole cell sections (Fig. 1b and Supplementary Fig. 4). In order to assess our registration accuracy, we adopted the strategy by Hoffman et al.^16^ to independently fit affine transformations to the TOM20 and LAMP1 landmarks. Evaluated over the area covered by both landmark sets, the agreement between these transformations yielded an estimated registration accuracy ε of 30.7 ± 12.3 nm (mean ± s.d., n = 7 cells; Fig. 1c). This estimate includes the alignment error between the two Exchange-PAINT rounds and is based on 5–10 LAMP1 landmarks per cell. Additional validation using independent test landmarks and factors limiting molecular-to-ultrastructural correspondence are described in Supplementary Note 2 and Supplementary Figs. 2 and 3.

Finally, we asked whether tkPAINT labeling and imaging before resin embedding compromised ultrastructural preservation. Mitochondrial membranes appeared similarly well preserved in sections that had undergone the complete EM-rePAINT workflow and in control sections processed for TEM without tkPAINT imaging (Fig. 1d). The spacing between the outer and inner mitochondrial membranes did not differ measurably (14.9 ± 1.4 nm versus 14.5 ± 1.3 nm, mean ± s.d.; n = 28 and 27 measurements from 11 mitochondria in 2 cells each; Fig. 1e). Ultrastructure was preserved homogenously throughout the 500 nm cryosection, confirming that sequential tkPAINT imaging in our recently developed SST imaging buffer^41^ did not noticeably affect cellular ultrastructure. In six consecutive 50 nm sections cut from the same tkPAINT-imaged cryosection, spanning 300 nm of the original cryosection, mitochondria with their cristae, a LAMP1-positive multivesicular body and a Golgi stack could be followed from section to section, with the tkPAINT signal registered to the first section (Supplementary Fig. 5).

Together, these results show that EM-rePAINT places multiplexed molecular localizations with 4 nm localization precision onto the ultrastructure of the same cryosection, achieving approximately 30 nm accuracy across whole cell sections, without measurably compromising ultrastructural preservation.

### EM-rePAINT identifies nuclear speckles within EM-defined interchromatin granule clusters

Having established the registration of tkPAINT and TEM images, we next asked whether EM-rePAINT could assign hallmark molecules of nuclear compartments to their corresponding ultrastructural counterparts. We initially found that the *en bloc* staining procedure used for the cytoplasmic structures shown in Fig. 1 provided insufficient contrast to resolve nuclear substructure, with limited differentiation between chromatin and other intranuclear structures (Fig. 2a).

In our previous work, tkPAINT resolved the nanoscale organization of nuclear speckles and their spatial relationship to transcriptionally engaged RNA polymerase II (Pol II)^30^. The speckle marker SRRM2, recognized by the SC35 antibody^42^, was enriched within compact nuclear domains surrounded by Pol II Ser5-phosphorylated signal^30^ (Fig. 2b). Nuclear speckles have classically been associated in EM with interchromatin granule clusters (IGCs), which appear as assemblies of 20–25 nm ribonucleoprotein granules within chromatin-poor regions of the nucleus^43,44^, to which SC35 was localized by immunogold electron microscopy^45^. We therefore asked whether EM-rePAINT could directly link SC35-positive domains identified by tkPAINT to recognizable IGCs in the corresponding nuclear ultrastructure.

To overcome the limited contrast of nuclear substructure, we poststained ultrathin resin sections with 5% uranyl acetate followed by Sato’s lead stain enhanced the contrast^46^, making chromatin, nucleolar subcompartments, and nuclear-envelope-associated structures readily distinguishable. Prominent clusters of electron-dense granules in the interchromatin space were morphologically consistent with IGCs (Fig. 2c), allowing us to test whether they corresponded to SC35-positive nuclear speckles.

We next performed EM-rePAINT for SC35 and correlated the resulting molecular maps with TEM images of the same nuclei. SC35-positive speckles colocalized with the granule-rich structures identified by TEM (Fig. 2d). Magnified views of individual speckles showed that the tkPAINT signal overlapped with the EM-defined granule clusters, whereas surrounding chromatin-rich regions contained substantially less signal. The same relationship was observed across multiple speckles and cells, both in whole-nucleus overlays and at the level of individual granule clusters (Supplementary Fig. 6).

In TEM, the clusters resolved into discrete electron-dense granules which appear interconnected to one another by fibrillar structures of lower electron density (Fig. 2d, right). Individual granules within the correlated regions measured 23.3 ± 1.5 nm in diameter (mean ± s.d.; 108 granules from 5 speckles in 3 cells, measured at 11,000×; Fig. 2e and Supplementary Fig. 6), consistent with the 20-25 nm diameter characteristic of IGCs^47^. SC35 enrichment within morphologically identified IGCs confirmed their association with the splicing machinery. These data demonstrate that EM-rePAINT can directly relate the molecular composition of nuclear speckles to their TEM-defined ultrastructure. Building on super-resolution studies of speckle organization^48^ and recent studies of speckle subphases and microphases^49,50^, further multiplexing and improved registration accuracy in EM-rePAINT could help resolve molecular organization relative to speckle ultrastructure.

### EM-rePAINT resolves endogenous NPM1 distributions within the nucleolus

We next turned to the nucleolus, a dense multiphase condensate and the site of ribosome biogenesis. Its ultrastructure has been extensively characterized by EM and is organized into three principal compartments^51^: the granular component (GC), dense fibrillar component (DFC) and fibrillar center (FC) (Fig. 3a). Transcription of ribosomal RNA (rRNA) occurs at the FC–DFC interface, followed by early pre-rRNA processing and modification in the DFC and subsequent pre-ribosomal particle assembly and maturation in the GC. Recent advances in cryo-electron tomography have further resolved the structures and spatial organization of pre-ribosomal intermediates *in situ* within the GC^52,53^.

Although the molecular composition of nucleolar domains has been extensively studied, accurately mapping endogenous proteins within the nucleolus remains challenging. Its high molecular density can restrict antibody penetration, leading to preferential labeling of accessible peripheral epitopes and ring-like labeling patterns that may be mistaken for endogenous protein distributions^54,55^. Fluorescent protein tagging avoids this limitation but requires modification of the protein of interest, potentially affecting its abundance, localization, or function^18,19^.

This challenge is particularly evident for nucleophosmin (NPM1), an abundant scaffold protein of the GC and DFC^56,57^. NPM1 immunolabeling often yields a prominent peripheral ring with relatively weak labeling of the nucleolar interior^54,55^. Mild proteolysis has been shown to improve antibody penetration into the nucleolus^54^. More recently, Chudzik et al. systematically characterized the mechanism underlying this labeling pattern as antibody trapping, in which abundant peripheral epitopes sequester antibodies before they can reach the interior^55^.

We observed a similar discrepancy in whole cells. Live-cell imaging of HCT-116 cells expressing GFP-tagged NPM1 displayed a broad, relatively uniform radial distribution across the nucleolus, whereas immunofluorescence (IF) of endogenous NPM1 in HeLa cells was strongly enriched at the periphery and declined toward the interior (Fig. 3c,d).

Unlike whole-cell IF, physical sectioning in tkPAINT directly exposes intracellular epitopes, thereby improving antibody accessibility within densely organized structures^30^. Accordingly, tkPAINT of endogenous NPM1 revealed abundant signal throughout the nucleolar interior (Fig. 3e), consistent with live-cell imaging of GFP-tagged NPM1 and previous immuno-EM studies^56,57^. EM-rePAINT directly mapped endogeneous NPM1 throughout the electron-dense EM-defined GC and DFC. Regions with little or no NPM1 signal corresponded to EM-defined FCs and chromatin rich domains^58^, distinguishing genuine compartment specific exclusion from labeling artifacts caused by restricted antibody penetration (Fig. 3f). At higher magnification, the corresponding TEM images further resolved the characteristic electron-dense granules of the GC (Fig. 3f, zoom-ins).

### EM-rePAINT reveals NPM1 retention during nucleolar condensation

Nucleoli in both the whole-cell and EM-rePAINT images displayed irregular, lobed shapes (Fig. 3c,e,f), characteristic of mammalian somatic cells^59,60^. Unlike simple liquid droplets, whose surface tension favors spherical shapes, nucleolar morphology is influenced by ongoing ribosomal RNA synthesis and interactions with surrounding chromatin. Nascent pre-rRNA has been proposed to form a viscoelastic network whose outward flow from spatially distributed transcription sites contributes to nucleolar shape^60^. In parallel, Ki-67-mediated chromatin anchoring at the nucleolar interface promotes chromatin invaginations and nucleolar morphology^59^.

Inhibition of RNA polymerase I (Pol I) induces a characteristic reorganization in which nucleoli round up and shrink, while the FC and DFC segregate into peripheral caps^61–63^. This transition is accompanied by redistribution of Ki-67 into nucleoplasmic foci^64^ and retraction of intranucleolar chromatin, together with associated FCs, toward the perinucleolar chromatin^58^ (Fig. 3g). These well-characterized structural changes offered a stringent test of EM-rePAINT, allowing us to examine the distribution of endogenous NPM1 within a profoundly reorganized nucleolus.

Actinomycin D (ActD) can induce this reorganization, but its effects depend on drug concentration and exposure time. We therefore screened treatment conditions and selected 25 nM ActD for 2 h, which reproducibly induced nucleolar cap formation (Methods and Supplementary Fig. 7). At this concentration, ActD preferentially inhibits Pol I transcription^65^.

Live-cell imaging of GFP-NPM1 in ActD-treated cells revealed the emergence of NPM1-depleted regions consistent with cap formation, followed by progressive rounding and shrinkage of the nucleolus over 2 h. Throughout this transition, GFP-NPM1 remained within the nucleolar body (Fig. 3h). TEM confirmed the characteristic reorganization into a compact, rounded nucleolus with a condensed GC and peripheral FC/DFC caps^61,62^ (Fig. 3i). At higher magnification, electron-dense granules were readily discernible within the GC but largely absent from the caps, consistent with the distribution of pre-ribosomal particles reported in a recent in-cell cryo-ET of ActD-treated HeLa cells^53^. We also observed a thin electron-dense layer surrounding the GC (Fig. 4).

**Fig. 4.**
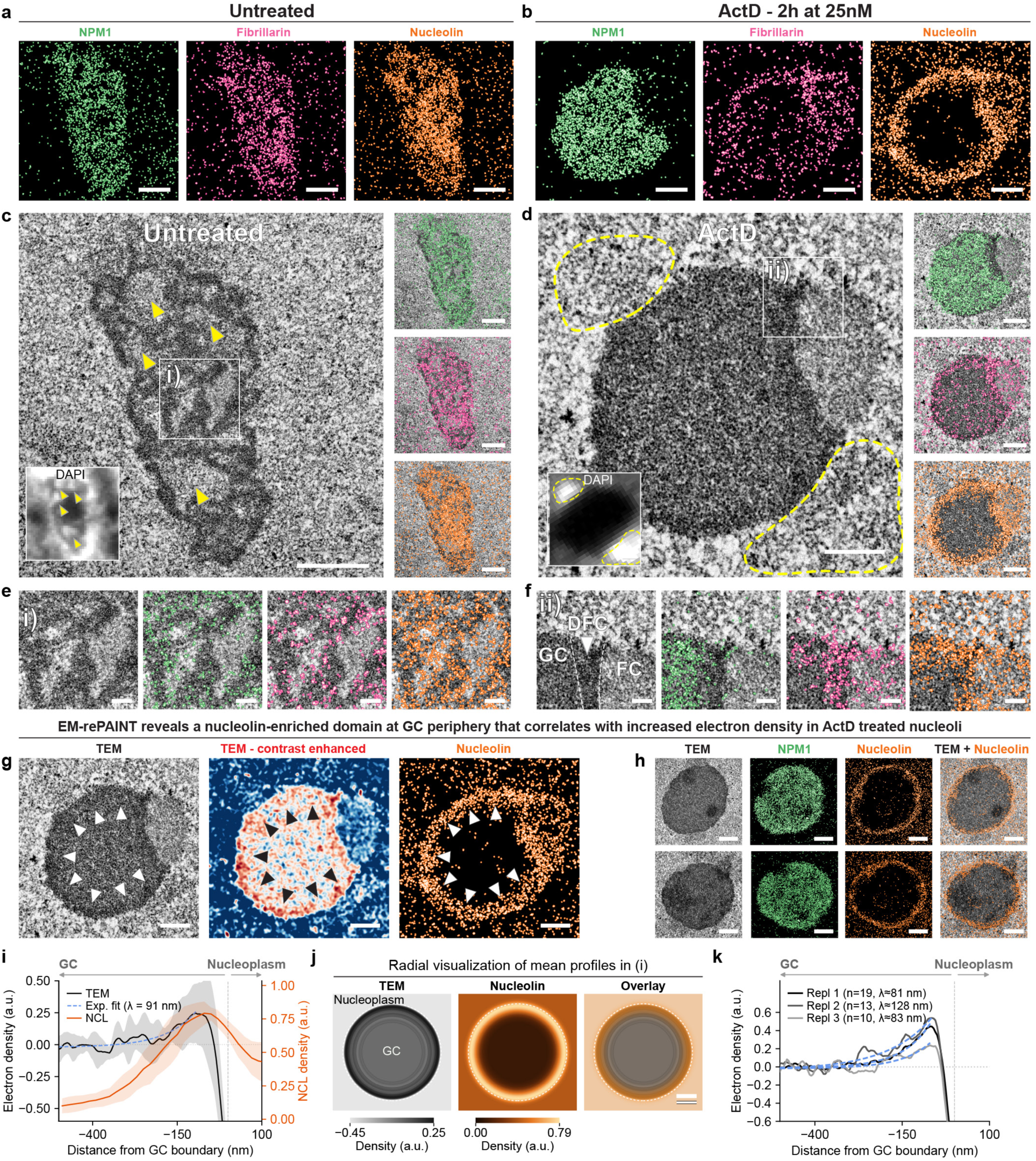
3-plex EM-rePAINT reveals molecular and ultrastructural reorganization of the nucleolus following Pol I inhibition. **a**, Multiplexed tkPAINT imaging of NPM1 (green), fibrillarin (FBL, magenta) and nucleolin (NCL, orange) in an untreated cell. **b,** As in **a**, in a cell treated with actinomycin D (ActD, 25 nM, 2 h). **c,** TEM image of the untreated nucleolus in **a**, with corresponding DAPI (inset); arrowheads mark DAPI-rich, chromatin-containing nucleolar domains. Box i, magnified in **e**. Right, NPM1, FBL and NCL individually overlaid on the TEM image (EM-rePAINT). **d,** As in **c**, for the ActD-treated nucleolus in **b**. Yellow dashed outlines mark DAPI-bright, perinucleolar heterochromatin patches that coincide with electron-dense regions. Box ii, magnified in **f**. **e,** Magnified region i (from **c**): TEM and the NPM1, FBL and NCL channels individually overlaid. **f,** Magnified region ii (from **d**): TEM, with GC, DFC and FC labeled; NPM1, FBL and NCL channels individually overlaid, showing their segregation between these compartments. **g,** TEM, contrast-enhanced TEM and nucleolin (NCL) tkPAINT localizations of an ActD-treated nucleolus. Arrowheads mark the electron-dense peripheral layer, which coincides with the NCL-enriched rim. **h,** TEM, NPM1 and NCL tkPAINT localizations, and NCL localizations overlaid on the TEM image, for two further ActD-treated nucleoli. **i,** Electron density (TEM) and nucleolin (NCL) localization density as a function of distance from the manually traced GC boundary in ActD-treated nucleoli (n = 7, from two EM-rePAINT datasets), with the NCL curve’s display axis range set so its peak renders at the same height as the TEM curve’s peak, showing the spatial correspondence between the electron-dense layer and NCL enrichment at the GC periphery (mean ± SD), with a fitted exponential curve (λ ≈ 91 nm) describing the TEM density increase from the GC interior to its periphery. **j,** Radial visualization of the averaged TEM electron-density and NCL localization-density profiles in **i**. **k,** Electron density across the GC-chromatin interface in ActD-treated nucleoli from an independent, TEM-only cryosection dataset not imaged by tkPAINT (three biological replicates, n = 19, 13 and 10 nucleoli; 42 total), confirming the peripheral electron-dense layer independently of PAINT-based segmentation; dashed lines show fitted exponential curves for each replicate (λ ≈ 81, 128 and 83 nm). Scale bars, 1 µm in **b**, **c**, **e** and **h**, 0.5 µm in **d**, **f** and **g**, 200 nm in the zoom-ins of **e** and **f** and 500 nm in **j**.

In contrast to live-cell imaging, following ActD treatment, whole-cell IF of endogenous NPM1 revealed a pronounced peripheral ring with a largely unlabeled interior (Fig. 3j). This pattern would suggest relocalization of NPM1 to the nucleolar surface, compared to its distribution observed with GFP-NPM1.

Using EM-rePAINT, we instead found endogenous NPM1 distributed throughout the condensed nucleolus, with the tkPAINT localizations mapping onto the compacted GC in TEM (Fig. 3k). Intranucleolar NPM1 localization density, normalized to the nucleoplasmic mean, increased from 14.6 ± 1.8-fold in untreated cells to 18.6 ± 1.5-fold after ActD treatment (mean ± s.d. of replicate means, n = 2 independent experiments; Fig. 3l). These observations are consistent with retention and condensation of endogenous NPM1 within the shrinking GC rather than its redistribution to the nucleolar periphery. At this dose and time point, the peripheral NPM1 pattern observed by whole-cell IF therefore predominantly reflects restricted antibody accessibility rather than molecular relocalization.

### EM-rePAINT reveals a nucleolin-enriched electron-dense layer at the GC periphery following Pol I inhibition

We then extended EM-rePAINT to five-plex imaging, mapping NPM1 alongside fibrillarin (FBL), a marker of the DFC, and nucleolin (NCL), an abundant RNA-binding protein of the DFC and GC^56,57^. SC35 labeling confirmed the correspondence between nuclear speckles and interchromatin granule clusters established in Fig. 2, while additional TOM20 provided an independent structural validation of registration across mitochondrial and nucleolar regions (Supplementary Fig. 8).

In untreated cells, NPM1, FBL and NCL occupied distinct but partially overlapping regions throughout the nucleolus (Fig. 4a,c,e). DAPI-positive regions showed little NPM1, FBL and NCL signal, consistent with previously described chromatin-containing nucleolar domains and invaginations^58^. Following ActD treatment, FBL segregated into caps at the periphery of the condensed, NPM1-positive GC (Fig. 4b,d). In contrast, NCL underwent a striking redistribution, forming a distinct rim surrounding the GC and extending around the FBL-positive caps (Fig. 4d,f). This NCL-positive rim was detected in 70% of ActD-treated nucleoli (47 of 67) across three independent biological replicates (Supplementary Fig. 9). DAPI signal was largely depleted from the nucleolar interior and concentrated around the reorganized nucleolus, where bright patches corresponded to perinucleolar heterochromatin (Fig. 4d), characteristic of chromatin retraction following transcriptional arrest^58^. This peripheral NCL redistribution is consistent with previous live-cell imaging of EGFP-tagged NCL following ActD treatment^66^ and immunogold EM in Polr1c-deficient mouse embryos^67^.

Notably, EM-rePAINT mapped this NCL-enriched rim to a distinct electron-dense layer in TEM. This layer was clearly visible at the periphery of the NPM1-positive GC, demarcating its interface with the surrounding chromatin and nucleoplasm (Fig. 4g,h,i,j). The electron density of the GC increased progressively from the interior toward its periphery, followed by a sharp transition into the surrounding nucleoplasm (Fig. 4i). To quantify this correlation, we measured electron density and registered NCL localization-density profiles across the TEM-defined GC boundary in seven nucleoli from two EM-rePAINT datasets. NPM1 served as the fluorescence reference, while NCL was excluded from both registration and boundary definition. Both profiles showed peripheral enrichment, with maxima separated by approximately 30 nm, comparable to our earlier estimated registration accuracy (Fig. 4i, Supplementary Fig. 11). NCL signal exhibited a broader peripheral maximum that decayed more gradually into the nucleoplasm compared to the sharp drop in TEM electron contrast. The prominence of the NCL rim also varied with nucleolar ultrastructure: nucleoli with well-defined electron-dense boundaries exhibited a prominent NCL rim, whereas nucleoli with diffuse, irregular boundaries showed broader NCL distributions without a distinct rim (Supplementary Fig. 9).

The peripheral electron-dense layer could be followed through five consecutive 50 nm TEM sections from the same EM-rePAINT-processed nucleolus (Supplementary Fig. 10), confirming its presence across the sampled depth. We independently quantified the electron density gradient across the GC boundary in 42 ActD-treated nucleoli from three biological replicates (19, 13 and 10 nucleoli), processed without prior tkPAINT imaging or additional post-staining. Mean TEM profiles showed increased density at the GC periphery in all three biological replicates, although its magnitude varied within and between replicates (Fig. 4j). A similar increase was observed in conventionally prepared resin-embedded specimens (Supplementary Fig. 12). The rise in TEM electron density toward the GC periphery was well described by a single exponential length scale in both independent TEM-only datasets (plateau-to-peak window; three replicates each), with closely matching values (cryosections: λ = 97.5 ± 26.9 nm; resin-embedded: λ = 125.1 ± 21.3 nm, mean ± s.d.; Welch’s t-test, p = 0.24), demonstrating a comparable characteristic length scale of approximately 100 nm across the two preparation procedures. Hence, the observed peripheral electron-density enrichment was a reproducible ultrastructural feature across biological replicates and TEM preparation procedures.

Although peripheral accumulations of granular material^68^ and an additional electron-dense rim^69^ were reported in early EM studies, this feature has remained largely absent from established descriptions of ActD-induced nucleolar reorganization, which emphasize GC condensation and peripheral FC/DFC cap formation^61–63,70,71^. By correlating endogenous NCL enrichment with this electron-dense layer, EM-rePAINT brought this ultrastructural feature into focus and prompted its systematic investigation. These findings establish the association of endogenous NCL with a reproducible electron-dense region at the GC periphery, whose full molecular composition and functional importance remain to be determined.

## Discussion

EM-rePAINT combines highly multiplexed DNA-PAINT with EM, enabling endogenous molecules to be mapped at the single-molecule scale directly onto cellular ultrastructure. By performing tkPAINT^30^ on hydrated Tokuyasu cryosections before resin embedding, ultrathin sectioning and TEM imaging, the workflow retains 4 nm localization precision while achieving approximately 30 nm registration accuracy. This sequence combines the unique labeling advantages of Tokuyasu cryosections with the enhanced ultrastructural contrast afforded by heavy-metal staining and resin embedding^4,32–34,72^. Registration to the tkPAINT reference corrects compression introduced during ultrathin sectioning. Physical sectioning directly exposes intracellular epitopes, reducing artifacts caused by restricted antibody accessibility or permeabilization procedures without requiring genetic modifications of the target proteins. Moreover, corresponding EM image provides an independent structural reference for distinguishing protein distributions from labeling artifacts. These features make EM-rePAINT applicable to diverse biological specimens, including human-derived samples.

Across cytoplasmic organelles and nuclear compartments, EM-rePAINT demonstrated its versatility in assigning molecular identity to recognizable ultrastructural features. Semi-thin Tokuyasu cryosections confine molecular signal to the section thickness, reducing axial uncertainty when assigning them to ultrastructural features. Plastic serial sections further provide high-resolution three-dimensional context by tracing these features through cryosection depth. Mapping SC35-positive nuclear speckles onto interchromatin granule clusters (IGCs) confirmed a direct molecular-ultrastructural correspondence.

We further extended EM-rePAINT to five-plex imaging, mapping NPM1, FBL, NCL, SC35 and TOM20 within the same cryosections. Sequential Exchange-PAINT labeling supports further multiplexing^24^, with imaging dozens of targets already demonstrated in cells^25,26^. Extending EM-rePAINT to tens of molecular targets could reveal spatial relationships among endogenous proteins within individual organelles and cellular compartments while avoiding artifactual labeling patterns. In nuclear speckles, for example, expanded protein and RNA panels could resolve how splicing factors, MALAT1 and poly(A)+ RNA are organized relative to individual IGs and their connecting fibrillar structures^43,44^.

Our nucleolar analysis highlights an important advantage of performing tkPAINT on hydrated Tokuyasu cryosections. EM-rePAINT mapped endogenous NPM1 throughout the EM-defined GC and DFC in untreated nucleoli and showed that its distribution closely matched the compacted GC after Pol I inhibition. NPM1-depleted regions corresponded to FCs and nucleolar vacuoles. Whole-cell immunolabeling instead produced artifactual peripheral enrichment in untreated cells and apparent depletion from the nucleolar interior after ActD treatment, illustrating how restricted antibody penetration can distort inferred protein distributions^54,55^. By independently relating endogenous protein localization to ultrastructurally defined compartments, EM-rePAINT can distinguish molecular exclusion from limited probe accessibility, a challenge that extends beyond nucleoli to other densely packed cellular environments^73^.

The association of NCL enrichment with increased electron density at the GC boundary suggests that Pol I inhibition reorganizes not only the canonical nucleolar subcompartments but also the interface between the GC and surrounding nucleoplasm. Although earlier EM studies described peripheral granular accumulations and electron-dense rims^68,69^, their molecular organization remained unresolved. By linking endogenous NCL enrichment to this peripheral ultrastructural feature, EM-rePAINT reveals an additional aspect of nucleolar reorganization beyond the well-characterized segregation of FC/DFC components into peripheral caps.

One possible origin of this layer is the redistribution of proteins associated with pre-existing nucleolar domains. The recently characterized periphery of the dense fibrillar component (PDFC) contains NCL, URB1, DDX21 and other rRNA-processing factors^66,70^. However, the PDFC surrounds individual DFC units, whereas the electron-dense layer identified here lies at the outer boundary of the GC. NCL is highly mobile and intrinsically disordered, and loss of nascent rRNA during nucleolar stress, together with changes in molecular density, local pH and charge environment, could drive accumulation of NCL and associated RNPs at this interface^71,74,75^. Furthermore, NCL interactions with RNA and rDNA-associated chromatin^76^, alongside previously described reorganization of the nucleolar rim following Pol I inhibition^59^, provide additional mechanistic context for hypotheses on the formation of this layer. Mapping an expanded panel of PDFC, rDNA, and pre-rRNA markers will help establish whether the electron-dense layer represents a reorganized pre-existing compartment or a novel, transient structure during nucleolar stress.

Several technical advances could also further close the gap between the 30 nm registration accuracy and the sub-5 nm localization precision of tkPAINT^30^. Current registration is limited by linkage error, section-depth mismatch, and deformation during resin embedding and ultramicrotomy. Smaller, more stoichiometric labels, including nanobodies or genetic tags could reduce linkage error and improve molecular assignment^77,78^. In addition, replacing chemical fixation with high-pressure freezing followed by freeze substitution and rehydration offers a route to reduce structural artifacts while retaining compatibility with Tokuyasu cryosectioning^79,80^.

EM-rePAINT also provides a path toward three-dimensional molecular–ultrastructural mapping. Integrating the 3D localization capabilities of tkPAINT^30^ with volume EM^35^ would enable molecular and ultrastructural information to be tracked through depth, addressing the axial mismatch between projected tkPAINT localizations and individual 50 nm TEM sections. More broadly, it complements methods such as cryo-ET, which allows structural identification of macromolecular complexes in near native vitrified cells^53^, by mapping multiplexed endogenous targets, including disordered proteins and nucleic acids, across substantially larger cellular areas.

EM-rePAINT establishes cellular ultrastructure as a reference framework for nanoscale molecular mapping. By registering multiplexed, single-molecule maps of endogenous proteins directly to their ultrastructure, it reveals spatial relationships between molecular organization and cellular architecture that remain inaccessible to either fluorescence microscopy or EM alone.

## Methods

### Materials

Unmodified, dye-labeled, and modified DNA oligonucleotides were purchased from Integrated DNA Technologies, Metabion and Biomers. Unmodified oligos were purified via standard desalting and modified oligos via HPLC. Sample chambers were ordered from Ibidi GmbH (8-well 80827 and 18-well 81817). Tris 1M pH 8.0 (AM9856), EDTA 0.5M pH 8.0 (AM9261), Magnesium 1M (AM9530G) and Sodium Chloride 5M (AM9759) were ordered from Ambion. Ultrapure water (15568025), PBS (20012050), Dulbecco’s modified Eagle’s medium (DMEM)-high glucose GlutaMAX^TM^ (10566016, Gibco), DMSO (dimethyl sulfoxide, D12345), DTT (1,4-dithiothreitol; A39255), DAPI (D1306), and Hoechst 33342 (62249) were purchased from Thermo Fisher Scientific. Glycerol (65516-500ml), (+-)-6-Hydroxy-2,5,7,8-tetra-methylchromane-2-carboxylic acid (Trolox) (238813-5G), methanol (32213-2.5L), Triton-X 100 (93443), Sodium Azide (S2002), HEPES (H4034-100G), Glycine (G8898), Sodium borohydride (213462-25G), Sodium hydroxide (P3911-1kg), Actinomycin D (A9415-5mg), DMEM-high glucose (D1145, Gibco), Fetal bovine serum (FBS) (F2442), Sodium sulfite (S0505-250g), PIPES (P6757), Pig skin gelatin (G2500), Toluidine blue (89640), Sodium borate (B9876-500g), Maleic acid (M0375), Chloroform (288306) were purchased from Sigma-Aldrich. Bovine serum albumin (BSA) (001-000-162) was purchased from Jackson ImmunoResearch Laboratories. Aurion BSA-c^TM^ (EMS, 25558), Osmium tetroxide crystals (19110), 5% Potassium ferrocyanide [K₄[Fe(CN)₆]] aqueous solution (25154-5), Thiocarbohydrazide (TCH) (21900), Uranyl acetate (UA) (22400), Embed 812 embedding kit with BDMA (14121), 2 × 1 mm EM grids, oval hole, Cu (2010-Cu), Formvar powder (15800), Lead citrate (17800), Lead acetate (17600), Lead nitrate (17900), Sodium citrate (21140), EM grade paraformaldehyde (FA), EM grade Glutaraldehyde (GA) was purchased from Electron Microscopy Sciences (15714). Primary anti-TOM20 (mouse, ab56783), anti-nucleolin (rabbit, ab22758), ant-RNA Pol II S5p (ab5131), and anti-SC35 (mouse, ab11826) were purchased from Abcam. Primary anti-fibrillarin (rabbit, 2639) and ant-LAMP1 (rabbit, 9091) was purchased from Cell Signaling. Primary anti-NPM1 (mouse, clone FC-61991, 32-5200) was purchased from ThermoFisher Scientific. Secondary goat anti-rabbit with Alexa647 (A21245) and goat anti-mouse with Alexa Fluor 568 (A11031) were purchased from Thermo Fisher Scientific. Unconjugated secondary goat anti-mouse (115-005-003) and donkey anti-rabbit (711-005-152) antibodies were purchased from Jackson ImmunoResearch Laboratories. Massive-sdAB 4-plex kit was purchased from Massive Photonics (1313). Rabbit IgG multiplexing blocker (K0202-50) was purchased from NanoTag. 0.5-mL Amino Ultra Centrifugal Filters with 50 kDa molecular weight cutoffs were purchased from Millipore (UFC5050). DBCO-sulfo-NHS ester cross-linker was purchased from Vector Laboratories (CCT-A124). Qubit Protein Assay (Q33211), NuPage 4-12% Bis-Tris protein gels (NP0323BOX), NuPage LDS Sample Buffer (NP0007) was purchased from Invitrogen. InstantBlue Coomassie Protein Stain was purchased from Abcam (ab119211). Ultra 35° Diamond knife, Knife 2 mm (20-UL), Cryo immuno Diamond Knife, Angle 35°, Knife 2 mm (DCIMM3520), Trim 90 trimming tool (TT-90), and Trim 45 trimming tool (TT-45) were purchased from Diatome. Cryo Specimen Pins, Bullseye (16948) were purchased from Ted Pella.

### Buffers

Buffer C (1× PBS, 500 mM NaCl) was used as the base of the imaging solution and was checked for pH. Imaging was performed in SST buffer^41^, prepared by combining 768 µL Buffer C, 24 µL 1 M sodium sulfite and 8 µL 100× Trolox (final concentrations 30 mM sodium sulfite and 1× Trolox; stock solutions below).

### Sodium Sulfite, Trolox

100× Trolox: 100 mg Trolox, 430 μL 100% Methanol, 345 μL 1 M NaOH in 3.2 mL H_2_O. Sodium Sulfite: 1,764 mg Sodium Sulfite, 14 mL H_2_O, and can be left at room temperature for at least 1 month.

### Sato’s lead

Sato’s lead was prepared by combining 0.1 g lead citrate, 0.1 g lead nitrate, 0.1 g lead acetate, and 0.2 g sodium citrate in a 15 mL conical tube. Separately, 5 mL of 4% sodium hydroxide (NaOH) was prepared by dissolving 0.2 g NaOH in 5 mL of degassed Milli-Q water. The components of Sato’s lead citrate were initially suspended in 8.2 mL of degassed Milli-Q water and vortexed for several minutes, producing a milky suspension. Subsequently, 1.8 mL of 4% NaOH was added, and the solution was mixed until it became clear. The presence of a small white precipitate at the bottom of the tube was considered acceptable. Before use, the solution was transferred to a 5 mL syringe and passed through a 0.2 µm syringe filter.

### Conjugation of antibodies with docking strands

DNA-antibody conjugations were performed in 0.5-mL Amino Ultra Centrifugal Filters with 50 kDa molecular weight cutoffs with DBCO-sulfo-NHS ester cross-linker, which was dissolved at 20 mM DMSO and stored in single-use aliquots at −80° C. This cross-linker links azide-functionalized DNA oligonucleotides to surface-exposed lysine residues. Azide-functionalized DNA oligonucleotides were stored in 1 mM deionized water. Critically, all antibodies were ordered carrier-free, as common preservatives such as bovine serum albumin and sodium azide interfere with the conjugation reaction. First, 500 µL PBS was added to the Amicon filters, which were centrifuged for 5 min at 10,000 rcf. After wetting the filters, 25 µg antibody was added and washed twice with PBS. For each wash, PBS was added to a total volume of 500 µL, and the filters were centrifuged for 5 min at 10,000 rcf. If after the second spin, the total volume remaining in each filter was greater than 100 µL, the filters were centrifuged again for 5 min at 10,000 rcf. After the second PBS wash, a 20-fold molar excess of DBCO-sulfo-NHS ester cross-linker and a 20-fold molar excess of DNA oligonucleotide were added, and after gentle mixing, each conjugation reaction was incubated in the dark at 4° C overnight. The following day, conjugated antibodies were washed three times with PBS, as described above. To elute the antibody, the filter was inverted in a fresh tube and centrifuged for 2 min at 1,500 rcf. The conjugated antibody was transferred to a clean tube, and concentrations were measured using the Qubit Protein Assay. DNA-antibody conjugation was confirmed by comparing unconjugated and conjugated antibodies on NuPage 4-12% Bis-Tris protein gels. For each sample, 0.5 µg total protein was added to NuPage LDS Sample Buffer and 50 mM DTT. Protein was denatured at 80° C for 10 min. Gels were run at 75 V for 5 min, then at 180 V for 60 min. Gels were stained with InstantBlue Coomassie Protein Stain for 15 minutes at room temperature, rinsed with water, and imaged on a Sapphire Biomolecular Imager (Azure Biosystems).

### Cell culture and plating

HeLa cells (RRID: CVCL_0030) were maintained in DMEM supplemented with 10% fetal bovine serum at 37°C with 5% CO_2_ and were checked regularly for mycoplasma contamination. For imaging of whole HeLa cells, ∼10K cells were seeded after passaging in each well of an Ibidi 8-well chamber, placed in the incubator overnight and fixed the following day. For preparation of cell pellets for cryosectioning, ∼1 million cells were seeded in T-75 flasks and placed in the incubator until reaching 70 % confluency.

HCT-116 cells expressing GFP-tagged NPM1 from the endogenous locus^81^ were cultured under standard conditions (37°C and 5% CO_2_) in sterile, TC-treated, non-pyrogenic, polystyrene tissue culture dishes (Corning) in DMEM GlutaMAX. One day before imaging, 60,000 cells were seeded onto 8-well chamber slides and allowed to adhere for 6 h. Hoechst 33342 (0.2 µg ml^−1^) was added to the cell culture medium for nuclear staining 30 min before imaging.

### Live-cell imaging

Live-cell imaging was performed on an LSM880 Airyscan microscope equipped with a Plan-Apochromat ×63/1.40 oil differential interference contrast objective, with cells maintained at 37°C and 5% CO_2_; the GFP channel was acquired in Airyscan mode.

### Actinomycin D treatment

Actinomycin D (Act D) concentrations of 5, 25, and 100 nM were tested for 2 and 4 h to identify conditions that produced characteristic fibrillarin cap formation. Based on these experiments, cells were treated with 25 nM Act D prepared from a 500 nM stock solution in DMSO and diluted in DMEM, for 2 h at 37 °C with 5% CO2 before fixation.

### Fixation and immunofluorescence labeling of whole HeLa cells

24h after seeding HeLa cells in Ibidi 8 well chambers, cells were fixed using 3% FA and 0.1% GA for 10min. Next, samples were washed 3× in PBS and quenched in freshly prepared 0.1% sodium borohydride in PBS for 7 minutes, and then were washed 4× in PBS (30s, 60s, 2×5 min). The samples were then both blocked and permeabilized in 3% BSA and 0.5% Triton X-100 in PBS at room temperature for 30 min. Next, primary antibody was incubated overnight at 1:200 in 3% BSA and 0.5% Triton-X 100 in PBS overnight at 4 °C. The next morning, samples were washed 3× in PBS for 5min and immunofluorescent secondary antibody was added at 1:1000 in 3% BSA and 0.5% Triton-X 100 in PBS and incubated in the dark for 1h at room temperature. Samples were washed 3× in PBS for 5min, stained with 30 nM DAPI in PBS for 3min, washed again with PBS, and imaged.

### HeLa cell preparation for cryosectioning

HeLa cells were processed according to previously published protocols^81^. In brief, HeLa cells were grown in T-75 flasks and once reaching 70% confluence, were fixed in 2% FA for 30 min. Cells were then further fixed with 4% FA for 24h at 4°C. After fixation cells were washed three times, for 5 min each time in 100 mM PIPES and incubated for 10 min in 0.15% glycine in 100 mM PIPES buffer to quench residual aldehydes. To facilitate harvesting, 1.5 ml of 1% gelatin was added to the culture dish or flask and spread evenly over the cell layer. Cells were then detached using a cell scraper, collected into a 1.5 ml microcentrifuge tube, and gently pelleted by centrifugation at <200 × g for 5 min. The supernatant was removed and the cell pellet was resuspended in 1 ml of melted 12% gelatin for 30 min at 37°C, with gentle mixing by tapping the bottom of the tube every 10 min. After infiltration, cells were rapidly pelleted by centrifugation at 6,000 × g for 1 min before being solidified on ice for 30 min. The tip of the tube was cut off with a razor blade, and the gelatin-embedded pellet was released from the plastic by adding a small drop of 2.3 M sucrose. Using a double-edged razor blade, approximately 0.5 mm³ blocks were cut from the region containing the cell pellet and infiltrated overnight at 4°C in 2.3 M sucrose under gentle agitation.

### Tokuyasu cryosectioning

Cryosectioning was performed on a Leica EM FC7 unit set at a temperature of −80°C. The front face of the block was first trimmed using a 90° trimming tool at 200 nm feed at maximum cutting speed until the sample was reached (Supplementary Fig. 1). The antistatic unit was used at high intensity during trimming to reduce debris accumulation on the blade. To assess whether the sample had been reached and to evaluate the pellet quality, a 500 nm test section was cut at 1 mm/s, picked up in a drop of ice-cold 2.3 M sucrose, thawed at room temperature, transferred to a glass slide, stained with 1% toluidine blue for 30 s on a 90°C hot plate, rinsed extensively with water, and inspected by light microscopy. The block was then trimmed to generate a rectangular cutting face, typically 250 × 375 × 70 µm (Supplementary Fig. 1), using a 100 nm feed at maximum cutting speed, with the antistatic unit used to prevent debris buildup. The block was then sectioned using a cryo-diamond knife, with the short side of the rectangular block face oriented parallel to the knife edge. Semi-thin sections were cut at 0.5 µm thickness using a cutting speed of 0.3–0.6 mm/s. During sectioning, the antistatic unit was adjusted so that sections would glide on the blade. A hair tool, made from animal hair, was used when necessary to help guide sections along the knife surface (Supplementary Fig. 1). Only smooth and homogeneous sections were collected. If sections showed compression, uneven thickness, or other cutting artifacts, a different region of the knife edge was used. Once two to three suitable sections had been generated, they were gently detached from the blade with the hair tool and moved toward the center of the knife and collected using a 2.5 mm pick-up titanium loop containing a drop of pick-up solution (1% methyl cellulose and 1.15 M sucrose). The size of the drop was controlled by adjusting the speed and angle at which the loop was withdrawn from the pick-up solution. After the loop was introduced into the cryochamber, the drop was allowed to partially freeze. When approximately 70% of the drop had frozen, the drop was pressed gently but firmly onto the knife surface for a few seconds. The loop was then removed from the cryochamber and allowed to thaw at room temperature. The drop containing the sections was placed at the center of a well in the Ibidi chamber. After the pick-up solution had completely dried, cryosections on coverslips were stored at room temperature until further processing.

### Labeling of cryosections for tkPAINT

8-well chambers containing cryosections were washed for 30 minutes at 37°C in PBS for gelatin removal and then washed 3× in PBS at room temperature under agitation for 5 min for sucrose removal and quenched with 100mM glycine in 100mM HEPES for 15 min. Next, cryosections were rinsed 3× in 100mM HEPES and ready for labeling. Cryosections were blocked in 1% BSA-c^TM^ in 100mM HEPES for 30 minutes. As a general rule of thumb, high antibody concentrations and short incubation times are preferred over low concentration and extended incubations ^2^, primary antibodies were diluted 1:5-1:10 in 1% BSA-c^TM^ in 100 mM HEPES. A droplet of antibody solution was placed in the center of each well, and samples were incubated for 3h at room temperature. For systematic optimization, antibody titration series are recommended. Following primary antibody incubation, cryosections were washed 3× for 5 min in 100 mM HEPES with agitation. Unless otherwise noted, sections were then incubated with secondary nanobodies (1:5–1:10) for 1 h at room temperature, followed by three 5 min washes in 100 mM HEPES with agitation. The NCL primary antibody was preincubated with its corresponding secondary nanobody, each diluted 1:2.5 in PBS. Unconjugated excess blocking nanobody was then added for 5 min before the mixture was added to the sample for incubation to prevent crosstalk^25^. Cryosections were then stained with 30 nM DAPI in PBS for 3min and washed again with PBS. Lastly, ∼10 pM of imager strand in SST imaging buffer was added for tkPAINT imaging. Note that DAPI staining could fade for several rounds of washing, especially for Exchange-PAINT experiments. However, staining could be simply recovered by performing another round of DAPI staining at the same concentration as stated above.

For multiplexed tkPAINT imaging, samples were washed after each imaging round and incubated overnight in blocking buffer before the labeling and imaging procedure was repeated for the next target. For five-target imaging, TOM20 was labeled after the four-plex experiment using a secondary antibody that also recognized previously applied nucleolar primary antibodies of the same host species. The resulting additional imaging round contained both mitochondrial and nucleolar signal, providing a structural check of the same registration transformation across the two regions (Supplementary Fig. 8). After the final imaging round, cryosections were fixed in 1% GA for 10 minutes, washed 3× in PBS, and stored at 4°C until CLEM processing.

### Combined spinning disk and TIRF super-resolution microscopy setup

Spinning disk confocal and total internal reflection fluorescence (TIRF) microscopy were performed on the same Nikon Ti2 inverted microscope equipped with a Perfect Focus System, a Yokogawa spinning disk unit (CSU-W1, Yokogawa Electric), a Nikon Ti-TIRF-EM Motorized Illuminator, a Nikon LUN-F Laser Launch with single-fiber output (488, 561, 594, and 640 nm), and a Lumencor Spectra X LED illumination unit. An oil-immersion objective (Apo TIRF 100×/1.49 DIC N2) was used for all experiments.

For spinning disk confocal imaging, a Di01-T405/488/568/647-13 × 15 × 0.5 dichroic mirror (Semrock) or a t540spxxr-uf1 dichroic mirror (Chroma) was used. Fluorescence emission was filtered using a 607/36 nm emission filter (Semrock) or ET585/65m and ET542lp filters (Chroma) and recorded on an EMCCD camera (iXon 897, Andor Technologies).

For tkPAINT imaging, the microscope was operated in objective-type TIRF mode using the 560 nm laser line. Fluorescence emission was passed through a Chroma ZT 405/488/561/640 multiband dichroic mirror mounted in a Nikon TIRF filter cube and a Chroma ET595/50m bandpass emission filter mounted on a Sutter emission filter wheel within the infinity space of the microscope. Images were acquired using an sCMOS camera (Zyla 4.2, Andor Technologies) mounted on a standard Nikon camera port. This microscope was used for all tkPAINT datasets except the SC35 and Pol II Ser5-phosphorylated dataset of Fig. 2b (Supplementary Table 4), imaged on the TIRF microscope described below.

### TIRF

**s**uper-resolution microscopy setup used for SC35/Pol II dataset (Fig. 2b). The SC35 and RNA polymerase II Ser5-phosphorylated (Pol II S5p) Exchange-tkPAINT dataset of Fig. 2b (Supplementary Table 4) was imaged on a separate inverted microscope (Nikon Instruments, Eclipse Ti2) with a Perfect Focus System, in an objective-type TIRF configuration with an oil-immersion objective (Nikon Instruments, Apo SR TIRF ×100, NA 1.49, oil). A 560-nm laser (MPB Communications, 1 W) was used for excitation, coupled into the microscope via a Nikon manual TIRF module, passed through a cleanup filter (Chroma Technology, ZET561/10) and coupled into the objective with a beam splitter (Chroma Technology, ZT561rdc). Fluorescence was spectrally filtered with an emission filter (Chroma Technology, ET600/50m and ET575lp) and imaged on an sCMOS camera (Hamamatsu Fusion BT) without further magnification, giving an effective pixel size of 130 nm after 2×2 binning. TIR illumination was used throughout; the central 1,152 × 1,152 camera pixels (576 × 576 after binning) were used as the region of interest. Raw data were acquired with µManager (version 2.0.1).

### Imaging conditions

All tkPAINT microscopy data was recorded with the sCMOS camera (2048 × 2048 pixels, pixel size: 6.5 µm) or EMCCD (1024 × 1024 pixels, pixel size: 13 µm). Both microscope and camera were operated with the Nikon Elements software at 2×2 binning and cropped to the center 512 × 512 pixel field-of-view. The camera read out rate was set to 200 MHz and the dynamic range to 16 bit. For detailed imaging parameters specific to the data presented in all main and supplementary figures refer to Supplementary Table 4.

### Electron microscopy staining and resin embedding

Following fluorescence imaging and postfixation in 1% GA, cryosections were processed for electron microscopy. All staining and washing steps were performed within the ibidi chamber, and all staining solutions were prepared immediately before use. Samples were first incubated in reduced osmium solution (1% osmium tetroxide, 1.25% potassium ferrocyanide, 100 mM PIPES pH 7.2) for 15 min on ice and then washed five times with ice-cold Milli-Q water. Samples were subsequently incubated in 1% thiocarbohydrazide (TCH) in water for 15 min at room temperature, followed by five washes with Milli-Q water at room temperature. The samples were then stained with ice-cold aqueous 1% osmium tetroxide for 15 min on ice, washed five times with ice-cold Milli-Q water, and rinsed twice with ice-cold 50 mM maleate buffer (pH 5.5). Samples were stained with 1% uranyl acetate (UA) in 50 mM maleate buffer (pH 5.5) for either 15 min on ice or overnight at 4°C, protected from light. Following UA staining, samples were washed five times with ice-cold Milli-Q water and dehydrated through an ice-cold graded ethanol series. Samples were sequentially incubated in 50%, 70%, 90%, and 100% ethanol for 1 min each, followed by three additional incubations in 100% ethanol. The final incubation in 100% ethanol was performed for 10 min on ice. Ethanol was then replaced with 100% Embed 812 resin, and the samples were infiltrated for 15–30 min at room temperature with gentle agitation. The resin was replaced with freshly prepared 100% Embed 812, and infiltration was continued for an additional 30 min at room temperature with gentle agitation. This process was repeated two times before the resin was polymerized at 60°C for at least 48 h.

### Block mounting and ultrathin sectioning

Following resin polymerization, the glass coverslip was detached from the ibidi chamber by repeated thermal-shock cycles. The entire chamber was immersed in liquid nitrogen until bubbling ceased and then immediately transferred to boiling water. This procedure was repeated until the coverslip detached completely and no visible glass remained on the resin surface. Under optimal conditions, coverslip removal required two to three cycles. Individual wells were separated from the chamber using a clamp, saw, hammer, and razor blades, taking care not to damage the surface containing the sample (Supplementary Fig. 1). Each block was partially sanded and mounted onto a sample holder consisting of a BEEM capsule tube filled with resin and polymerized. A small drop of cyanoacrylate adhesive was used to secure the block, which was allowed to cure for 24 h before sectioning. To prepare the sample for ultrathin sectioning, the mounted block was secured in the trimming chuck of an ultramicrotome. The sample was located using bottom illumination, and the region of interest (ROI) was identified and photographed using a Leica IC90 E camera mounted on the ultramicrotome tower. The resulting image was registered to the previously acquired low-magnification DAPI fluorescence image using the BigWarp plugin in Fiji, enabling precise localization of the ROI within the resin block (Supplementary Fig. 1). A square was marked around the target area using a syringe needle or another sharp tool to guide subsequent trimming. Excess resin surrounding the sample was first removed with a razor blade. The block face was then finely trimmed around the region of interest using a 45° trimming tool, while maintaining perpendicular edges to produce a clean, square cutting face (Supplementary Fig. 1). Ultrathin serial sections (50 nm thick) were cut using a diamond knife. Sections were gently stretched to mitigate compression artifacts using chloroform vapors (Supplementary Fig. 1) and collected on 2 × 1 mm Formvar- and carbon-coated slot grids.

### Post staining of sections on grid

All solutions used for post staining were prepared immediately before use with degassed Milli-Q water to minimize carbon dioxide contamination and reduce precipitate formation. Ultrathin sections were first stained with 5% UA, followed by Sato’s lead citrate. A glass Petri dish was lined with Parafilm, and drops of filtered UA solution were dispensed onto the surface. Grids were placed section-side down on the drops and incubated for 10 min at room temperature, protected from light. Following staining, the grids were washed with 30 drops of degassed Milli-Q water, blotted carefully, and allowed to dry for 10–15 minutes. Lead staining was performed in a covered glass Petri dish lined with Parafilm. A clean cap from a 50 ml falcon tube containing NaOH pellets was placed inside the dish, and water was added to the pellets immediately before staining. Additional NaOH pellets were positioned around the perimeter of the dish to absorb atmospheric carbon dioxide and minimize lead carbonate precipitation (Supplementary Fig. 1). Care was taken to keep the central staining area free of NaOH. Drops of freshly filtered Sato’s lead citrate were dispensed in the center of the dish, and the lid was replaced immediately. Grids were placed section-side down on the drops and incubated for 3 min at room temperature. The grids were then rinsed sequentially through 30 drops of freshly degassed Milli-Q water, blotted carefully, and transferred to a grid storage box. Before electron microscopy imaging, the grids were allowed to dry for at least 1 h. To assess the effect of post-staining on nuclear contrast (Fig. 2), the consecutive sections were imaged with and without post-staining, and the two images were aligned by a rigid transformation (rotation and translation) fitted to manually placed landmarks.

### TEM imaging

50 nm ultrathin sections were imaged on an FEI Tecnai Spirit T12 120 kV at an operating voltage of 80 kV. Images were acquired using an AMT XR16 digital camera. Pixel sizes were taken from the calibration stored in each image file; magnifications and pixel sizes of all TEM images are listed in Supplementary Table 5.

### tkPAINT image reconstruction

All tkPAINT imaging data were processed and reconstructed using the Picasso^21^ software suite, Fiji^82,83^ and custom, previously-published Python modules^84,85^. Sequential imaging rounds of untreated cells were aligned using redundant cross-correlation (RCC) in Picasso Render. After ActD treatment, NPM1, FBL and NCL segregate into distinct nucleolar subcompartments, which affected nanoscale alignment of a few nucleoli. In those cases, FBL and NCL datasets were aligned to NPM1 by manually adjusting translation in 0.1-camera pixel (13 nm) steps, assessed on renderings at tenfold oversampling.

### Localization precision

Localization precision was estimated by nearest-neighbor analysis (NeNA)^40^ as implemented in Picasso. Across all EM-rePAINT imaging rounds, localization precision was 3.76 ± 0.60 nm (mean ± s.d.). Values for each dataset are reported in Supplementary Table 4.

### Image registration of cytoplasmic organelles

tkPAINT and TEM images were registered with rePAINTer, a Python-based landmark-registration tool that we developed for this purpose (see Code availability), implemented using Napari^86^ and building on concepts of the Fiji plugin BigWarp^39^ and the Picasso software suite^21^. The tkPAINT dataset was used as the fixed image and the TEM image as the moving one (i.e. the transformed image) because tkPAINT data were acquired before resin embedding and ultrathin resectioning, which is known to introduce compression. Corresponding landmark pairs were manually placed along mitochondrial membranes, using the TOM20 signal in tkPAINT and the outer membrane profile in TEM (Supplementary Fig. 2). Landmark coordinates were recorded in raw camera pixel coordinates for tkPAINT and in raw TEM pixels, making registration independent of the PAINT rendering oversampling. Based on simulations (Supplementary Note 2), we placed at least 20 landmarks per benchmark cell (21–25; 161 in total across 7 cells), distributed across the field of view. A two-dimensional affine transformation was fitted to each cell’s landmark pairs by least squares. Thin-plate-spline transformations were also tested (Supplementary Note 2). For Fig. 1, tkPAINT localizations were rendered in Picasso with 20-fold oversampling of the 130 nm camera pixel (6.5 nm per pixel), and the TEM image was resampled onto the same grid by bilinear interpolation. Registered regions measured 485 ± 96 µm² (mean ± s.d.; range 358–619 µm²), with landmark convex hulls covering 32 ± 7%.

### Image registration of nuclear datasets

Nuclei and nucleoli in Figs. 2–4 were registered as described above for cytoplasmic organelles, but with fewer landmarks (∼6-8 per cell). In Fig. 2, landmarks were placed on corresponding DAPI and speckle features (7 landmarks for the nucleus in Fig. 2c, TEM at 4,800×). In Figs. 3 and 4, landmarks were placed on the corresponding nucleolar region in TEM, DAPI and NPM1 (6–8 landmarks per cell). For the seven nucleoli contributing to the quantitative TEM/NCL boundary profiles in Fig. 4i, landmarks were selected using NPM1 as the fluorescence reference, and NCL was excluded from both registration and boundary definition. Granule diameters were measured on the original, unregistered TEM images.

### Registration accuracy estimation

Registration accuracy was assessed in 7 cells from a single dataset in which TOM20 and LAMP1 were imaged in sequential Exchange-PAINT rounds in the same color channel. The rounds were aligned using redundant cross-correlation (RCC) in Picasso. We estimated registration accuracy using the method described by Hoffman et al. ^16^ (see Supplementary Note 2 for a details and interpretation). Affine transformations were fitted independently to the TOM20 and LAMP1 landmarks, and ε=|T_TOM20(x) − T_LAMP1(x)| / √2 was calculated on a 0.1 µm grid within the intersection of the TOM20 and LAMP1 landmark convex hulls. The median ε was calculated for each cell. As complementary validation, target registration error (TRE) was measured at independent LAMP1 landmark pairs (electron-dense lysosomes and late endosomes; 5–10 per cell, 48 total), excluded from the TOM20-based fit. The transformation fitted to all TOM20 landmarks was applied to the TEM coordinates of the LAMP1 landmarks, and TRE was calculated as the mean Euclidean distance between corresponding positions per cell. To evaluate performance on held-out TOM20 landmarks, the TOM20 landmark set was randomly divided into two halves (200 splits per cell), fitting on one half and measuring residuals on the other. TRE and ε are reported as mean ± s.d. across cells.

### Membrane-spacing measurements

To assess whether the tkPAINT workflow affects ultrastructural preservation, we compared the spacing between the outer and inner mitochondrial membranes in sections processed with the complete EM-rePAINT workflow and control sections prepared for TEM without tkPAINT imaging. TEM images were acquired at 80 kV at 13,000× (1.486 nm per pixel) or 11,000× (1.757 nm per pixel), with one field of view per magnification and condition. Pixel sizes were obtained from the calibration stored in each image file. Measurements were made manually using a line tool on the original, unregistered TEM images from the center of the outer membrane to the center of the inner membrane, with each line approximately perpendicular to both membranes. We measured 1–4 positions per mitochondrion, yielding 27 measurements for TEM and 28 for EM-rePAINT, from 11 mitochondria in 2 cells per condition. Measurements are summarized as mean ± s.d. across measured positions.

### Interchromatin-granule diameter

Granule diameters were measured manually along the short axis of individual electron-dense granules within SC35-positive IGCs, using one line per granule. TEM images were acquired at 11,000× (1.757 nm per pixel), with pixel sizes obtained from the calibration stored in each image file. Measurements were made on the original, unregistered TEM images, using the registered SC35 map only to identify the speckles. Five speckles from three cells of the SC35 1-plex dataset (Supplementary Fig. 6) were analyzed, with 20–23 granules measured per speckle (108 granules in total). Diameters are reported as mean ± s.d.

### Radial intensity profiles of NPM1

Nucleoli were segmented from the NPM1 channel (live GFP or immunolabelled), using Gaussian smoothing (σ=200 nm) and Otsu thresholding. The resulting masks were cleaned to remove small features and fill gaps using morphological operations with a 100 nm radius disk. Radial intensity profiles were calculated using an inward Euclidean distance transform, with radial position normalized from 0 (center) to 1 (boundary). Pixel intensities were normalized to the mean of the brightest 5% of pixels in each nucleolus and pooled into bins of width 0.06. Only bins containing data from at least 3 nucleoli were included. The analysis was performed on n=6 live-cell GFP and n=7 immunolabeled nucleoli (Fig. 3).

### NPM1 localization density in the nucleolus versus the nucleoplasm

Nuclei were segmented from the DAPI channel using Gaussian smoothing and Otsu thresholding. The masks were filled and restricted to the largest connected region overlapping a manually outline nucleus and the area imaged by PAINT. Nucleoli were segmented from the combined NPM1, FBL, and NCL render using 45 nm smoothing and morphological operations with a 100 nm radius disk. The nucleoplasm was defined as the nuclear region excluding all nucleoli. NPM1 localization density was calculated by dividing the number of NPM1 localizations by the mask area for each nucleolus and the nucleoplasm, then normalized to the mean nucleoplasmic density of the same dataset (Fig. 3). Four datasets were analyzed (n=2 datasets per condition), using the mean nucleolar fold-change from each dataset as the unit of replication.

### TEM contrast enhancement

For contrast-enhanced TEM images, the TEM image was Gaussian-smoothed (σ=max(3, round(0.01 × the image’s shorter side)) px) and thresholded at the 40th percentile. The largest connected region was retained, and its effective radius (√(area/π)) was used to erode the core mask by 12% of that radius. The median raw TEM intensity within the eroded mask was used as the baseline. Contrast was displayed as the baseline minus the TEM image with a Gaussian filter scaled to nucleolar size (0.0047 × the effective radius, corresponding to approximately 5 nm).

### TEM/NCL correspondence analysis at the GC boundary

To compare TEM electron density with NCL localization density, the boundary between the granular component and surrounding chromatin was manually traced in the TEM image for seven ActD-treated nucleoli with matched TEM and NCL data, excluding FC/DFC caps and focusing on the GC–chromatin interface (see also Supplementary Fig. 11). NPM1 landmarks were used for fluorescence-to-TEM registration, independently of NCL. TEM electron density was sampled by line profile perpendicular to the TEM boundary from −500 nm to +150 nm and baseline-recentered to zero using the region from −500 to −250 nm; NCL localization density was sampled in 20 nm equal-area radial bands over the same range and peak-normalized to its own maximum, before averaging across nucleoli (mean ± s.d.). For display, the TEM signal was inverted. The averaged profiles peak at −95 nm for TEM and −70 nm for NCL, with an approximately 25 nm separation (∼30 nm; Fig. 4i). The 20 nm sampling interval limits the precision of the reported peak positions; additional uncertainty arises from the registration (Supplementary Note 2).

### TEM-only analysis of chemically fixed, resin-embedded cryosections

As an independent comparison, we analyzed three biological replicates of conventionally fixed, resin-embedded cryosections that had not undergone tkPAINT processing and imaging (Cryosections_pellet_1/2/3; 42 nucleoli total). TEM electron density was measured using the GC boundary tracing method described above, with intensities sampled perpendicular to the boundary in 20 nm bins and normalized 0-to-1 scale between the granular component and chromatin for each imaging tile. The three replicates are shown separately as mean ± s.d. profiles on the same axis.

### TEM-only analysis of conventionally resin-embedded cell pellets

Each of the three ActD-treated cell pellets used for EM-rePAINT (Fig. 4i and Supplementary Fig. 9) was divided into two equal portions at the pelleting step (Supplementary Fig. 9b). One portion was processed for tkPAINT and EM-rePAINT as described above. The other was processed for direct resin embedding without cryosectioning or tkPAINT labeling. Electron microscopy staining and resin embedding were performed as described above (Electron microscopy staining and resin embedding), with the following modifications. Each staining step lasted 45 min and each dehydration step lasted 10 min. The pellets were infiltrated overnight at 4 °C in 50% resin, followed the next day by three changes of fresh 100% resin over 8 h at room temperature. The embedded pellets were sectioned at room temperature, and the sections were imaged as described above (TEM imaging). The conventionally prepared portions (Pellet_1/2/3; 45 nucleoli total) provided an independent comparison unaffected by cryosectioning or tkPAINT processing. TEM electron density was measured using the GC boundary tracing method described above.

### Exponential fit to the GC-interior density rise

For the TEM profiles in Fig. 4i, 4k and Supplementary Fig. 12, the rise in electron density from the GC-interior plateau to its peak was fit with a single-exponential model y(d)=C+A·exp(d/λ) using non-linear least squares. The fit window spanned the full sampled domain on the GC-interior side to the profile’s own local turning point, excluding the subsequent sharp transition into the surrounding chromatin/nucleoplasm. Fits were performed on the pooled or replicate-averaged profile in each panel (Fig. 4i: n=7 nucleoli pooled; Fig. 4k and Supplementary Fig. 12b: three replicate-averaged profiles each). The length scale was compared between the cryosectioned (Fig. 4k) and conventionally resin-embedded (Supplementary Fig. 12b) datasets using a two-sided Welch’s t-test on the three replicate values per dataset.

### Software

Our rePAINTer package is available from www.github.com/johannessteinlab. Localization precision and figure renderings were computed with Python 3.10 and Picasso 0.9.5.^21^. Registration (rePAINTer, using napari 0.7.1^86^) and all quantitative analyses were performed in Python 3.10.

## Data availability

All data are available in the main text or the supplementary materials, and materials are available upon request.

## Code availability

Registration of tkPAINT and TEM images was performed with rePAINTer, a Python-based landmark-registration tool developed for this study: https://github.com/johannessteinlab. Super-resolution reconstruction was performed using the Picasso suite: https://github.com/jungmannlab/picasso. Previously-published custom Python packages employed in this study are available in public repositories: https://github.com/schwille-paint/picasso_addon and https://github.com/schwille-paint/lbFCS2. Additional custom code will be made available via github.com prior to publication.

## Acknowledgments

We thank Matthew Kraushar, Tugce Aktas, Sedona Murphy, David L. Spector, Beatrix Fauler, Séverine Kunz, Maike Stein, and Stephan Heucke for helpful discussions. We thank Gareth Griffith, Judith Klumperman, Nalan Liv, Jan van der Beek, Cilia de Heus, Marco Biggiogera, Ana Pombo, Ryan McMillan, and Michel Nofal for experimental advice and helpful discussions. We are grateful to Jihwan Lee for help with cell culture and providing HeLa cells. We thank Jenny Tam, Maurice Perez and Jennifer Shay for providing infrastructure and experimental support. We acknowledge biorender.com, which was partially used in the illustrations. The authors used Claude Sonnet 5 (Anthropic) and ChatGPT-6 Luna to assist in drafting and editing portions of the manuscript text, including figure legends and Methods paragraphs. We thank Chao-ting Wu, the Wu lab and the Center for Genome Imaging for helpful discussion and support.

## Author contributions

G.d.N. and J.S. conceived the integration of tkPAINT for EM-rePAINT. G.d.N. developed the correlative EM processing workflow, performed Tokuyasu and resin processing as well as respective sectioning, performed EM experiments and image registration, and analyzed data. R.T.P performed tkPAINT and IF experiments, and analyzed data. S.W. performed Tokuyasu processing and cryosectioning. J.E.S.G. performed tkPAINT experiments. H.N., I.S. and R.B. performed live cell imaging experiments and analyzed data. M.E. and J.W. performed initial experiments and contributed to experimental design. T.M., D.H., G.M.C. and A.L-J. contributed to experimental design, and provided infrastructure and reagents. J.S. conceived and supervised the study, performed initial experiments, developed analysis code and analyzed data. G.d.N., R.T.P. and J.S. wrote the paper with input from all authors. All authors read and approved the final manuscript.

## Supplementary Note 1. Methodological context of EM-rePAINT

EM-rePAINT builds upon pioneering developments in correlative light and electron microscopy (CLEM), Tokuyasu cryosectioning, super-resolution microscopy and DNA-PAINT. In order to put the methodological advance into context, we compiled three complementary literature tables. Supplementary Table 1 summarizes previous approaches combining single-molecule localization microscopy^87^. (SMLM) with electron microscopy, highlighting specimen preparation, localization precision, registration accuracy and multiplexing demonstrated to date. Supplementary Table 2 provides an overview of the technological capabilities of DNA-PAINT, including single-protein and Ångström-scale imaging, highly multiplexed molecular imaging, combinatorial multiplexing, quantitative molecular counting and imaging of different classes of biomolecules. Although not all of these capabilities have yet been implemented with EM-rePAINT, they illustrate the broader potential of integrating DNA-PAINT with cellular electron microscopy. Supplementary Table 3 summarizes Tokuyasu-based CLEM approaches, distinguishing two major workflows in which cryosections are i) directly processed for EM, commonly using uranyl acetate and methylcellulose embedding, from workflows involving ii) resin embedding and ultrathin resectioning after fluorescence imaging.

## Supplementary Note 2. Registration and registration accuracy

We measured registration accuracy in the seven cells of the TOM20/LAMP1 dataset used for Fig. 1, using 21–25 TOM20 landmark pairs per cell to fit the transformations (Supplementary Table 8).

### Registration model

We registered the TEM images to the pre-embedding tkPAINT reference using an affine transformation (Methods). The fitted scale factors differed by a factor of 1.13–1.18 (Supplementary Table 8), consistent with compression during sectioning. We also tested whether a thin-plate spline (TPS) could improve alignment by correcting local deformation. In simulations, unregularized TPS was less accurate than affine registration at every landmark count tested. With 30 landmarks, the errors were 29 nm for TPS and 16 nm for affine registration (Supplementary Fig. 3e). In the experimental dataset, we fitted both models using the same 21–25 TOM20 landmark pairs per cell and evaluated them on 48 independent LAMP1 landmark pairs across the seven cells. The mean error was 73.6 nm for affine registration and 134.5 nm for unregularized TPS. The affine fit estimates a single global transformation from all landmarks, so random placement errors can partly average out. Unregularized TPS matches every fitting landmark exactly, which can turn placement errors into local distortions. When we selected TPS smoothing by cross-validation on the TOM20 landmarks, the fit was approximately affine in four of seven cells, and the mean error at the independent LAMP1 landmarks dropped to 76.9 nm. Affine registration gave the lowest mean error at the independent landmarks, so we used it for TEM and tkPAINT alignment.

### Number and placement of landmarks

We used simulations to determine the number and spatial distribution of landmarks needed for registration (Methods; Supplementary Fig. 3b–e). When all sampled landmarks were used for fitting, the error at the remaining membrane points came within 10% of its plateau of approximately 16 nm with 12–15 landmarks. The leave-half-out estimate, obtained by a transformation based on half of the landmarks and testing on the other half, reached its plateau at 20 landmarks in all five synthetic cells. Therefore, we used at least 20 landmarks per cell. With nine landmarks and testing on a separate mitochondrion, the median error fell from 136 nm when the landmarks spanned less than 1% of the imaged area to 18 nm when they spanned more than 20% (Supplementary Fig. 3c,d). In the experimental cells, we selected well-separated mitochondria with clearly defined TOM20 signal and TEM outer membrane profiles. We distributed landmarks across the registered region and could place more than one on a large mitochondrion. The landmark convex hulls covered 23–44% of the registered area (32 ± 7%, mean ± SD) (Supplementary Table 8 and Supplementary Figs. 2b–d).

### Factors that limit correspondence independently of registration

Even with perfect registration, TOM20 localizations can differ from the outer mitochondrial membrane in TEM because of finite localization precision (4.3 nm by NeNA in both imaging rounds) and antibody linkage error (∼10–15 nm, Supplementary Fig. 3a). The two images also sample different depths. tkPAINT projects TOM20 signal from an estimated ∼200 nm sampling depth under TIRF illumination onto one plane^30^, whereas TEM samples an ultrathin section ∼50 nm thick. The projected outline can therefore differ from the TEM profile, particularly where a mitochondrion tapers or is inclined. A tilt of 0.5° between the section and the coverglass shifts the depth sampled by TEM by ∼220 nm across 25 µm. These effects can contribute to the measured landmark residuals along with registration error.

Registration accuracy. Following Hoffman et al.^16^, we estimated registration accuracy, ε, as described in Methods (Supplementary Fig. 2; Supplementary Table 8). Across seven cells, ε was 30.7 ± 12.3 nm (range 18–54 nm). This estimate was obtained over the area covered by both landmark sets and includes alignment between the Exchange-PAINT rounds. It describes agreement between two independently fitted transformations; systematic errors common to both transformations are not captured. The two landmark sets differ in size, and the √2 scaling assumes independent error contributions and comparable error statistics for interpretation as an individual transformation error.

### Complementary registration validation

Additional measures are defined in Methods and reported in Supplementary Table 8. The leave-half-out residual (fitting on half the TOM20 landmarks, testing on the other half) was 74 ± 22 nm (mean ± SD across seven cells). Target registration error (TRE) at the 48 independent LAMP1 landmarks was 74.2 ± 18.6 nm across cell means and 73.6 ± 44.4 nm across individual landmarks (median 67 nm); 75% of landmarks were within 100 nm and 96% within 150 nm. These distances include landmark placement, linkage and projection errors as well as registration error. Random contributions to individual landmark residuals can partly average out when fitting an affine transformation. TRE and ε therefore describe complementary aspects of registration performance.

### Registration accuracy for Figs. 2–4

The Figs. 3–4 nucleolar registrations used 4–8 landmarks concentrated over a much smaller area than the Fig. 1 benchmark, giving 4.5- to 9.1-fold higher landmark density (landmarks per µm² of the registered region). Hoffman et al.^16^ found that concentrating landmarks in a smaller sub-volume improved their own registration-agreement metric from a median of 89 nm to 27 nm, reflecting the benefit of higher local landmark density. On this basis, our estimate of local registration accuracy for the nucleolar datasets is approximately 30 nm, based on the Fig. 1 benchmark rather than an independent measurement. Higher landmark density supports localized registration, although accuracy also depends on landmark quality and distribution. The relative positions of the TEM and NCL density maxima in Fig. 4i should be interpreted in this context. The Fig. 2 registration used a comparable, not higher, landmark density to Fig. 1 and is reported only as providing compartment-level correspondence, consistent with the Methods.

### Effect of the registration on distances measured in TEM

We measured membrane spacings directly on the original TEM images (Fig. 1e). Sections with and without prior tkPAINT imaging were embedded, cut and imaged identically, so both conditions underwent comparable embedding and sectioning procedures. In the five registered cells with valid TEM calibration, the fitted transformations would scale distances by 0.88-1.04 along their principal axes, mapping a 15 nm spacing to approximately 13-16 nm.

---

**Supplementary Fig. 1.**
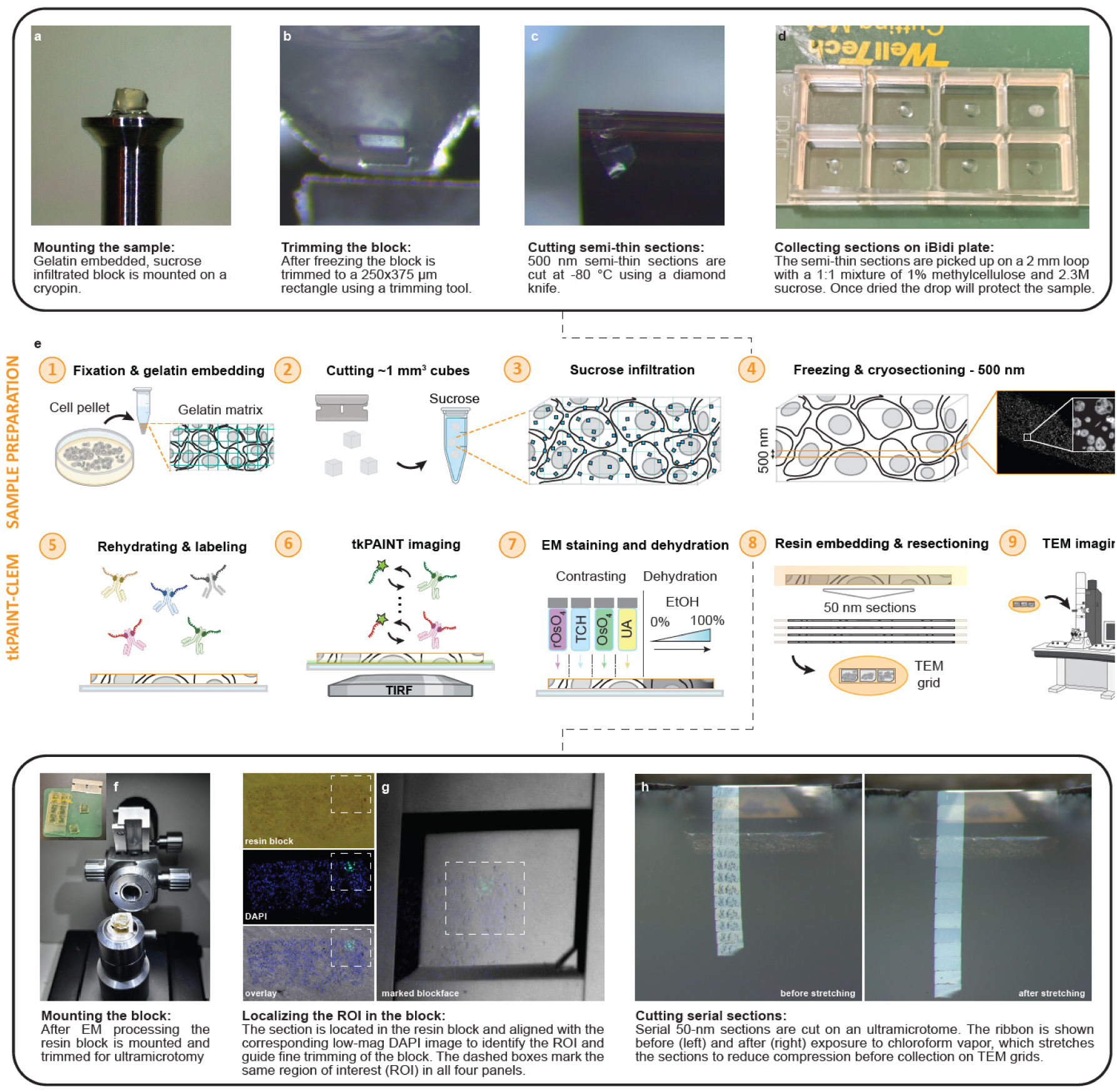
EM-rePAINT workflow and sample preparation. **a-d**, Tokuyasu cryosectioning. **a,** Gelatin-embedded, sucrose-infiltrated cell-pellet block mounted on a cryo pin. **b,** Frozen block trimmed to a rectangular cutting face of about 250 × 375 µm using a diamond trimming tool. **c,** Cutting 500 nm cryosections at −80 °C with a cryo diamond knife. **d,** Sections collected with a 2.5 mm loop in a drop of 1% methylcellulose and 2.3 M sucrose (1:1) and deposited into wells of an ibidi chamber. The dried drop protects the sections until labeling. **e,** Overview of EM-rePAINT workflow: (1) fixation and gelatin embedding of the cell pellet; (2) cutting of ∼1 mm³ blocks; (3) sucrose infiltration; (4) freezing and cryosectioning into 500 nm sections; (5) rehydration and labeling; (6) tkPAINT imaging under TIRF illumination; (7) heavy-metal staining using reduced osmium, thiocarbohydrazide, osmium, uranyl acetate (rOTO), followed by ethanol dehydration; (8) resin embedding and resectioning into 50 nm ultrathin sections; (9) TEM imaging. **f-h,** Resectioning of the same cryosection. **f,** Resin-embedded section mounted and trimmed for ultramicrotomy. **g,** Localization of the region of interest by aligning an image of the section within the resin block to a low-magnification DAPI image of the same section, guiding fine trimming of the block face. **h,** Serial 50 nm sections on the ultramicrotome knife before (left) and after (right) stretching with chloroform vapor, prior to collection on TEM slot grids.

**Supplementary Fig. 2.**
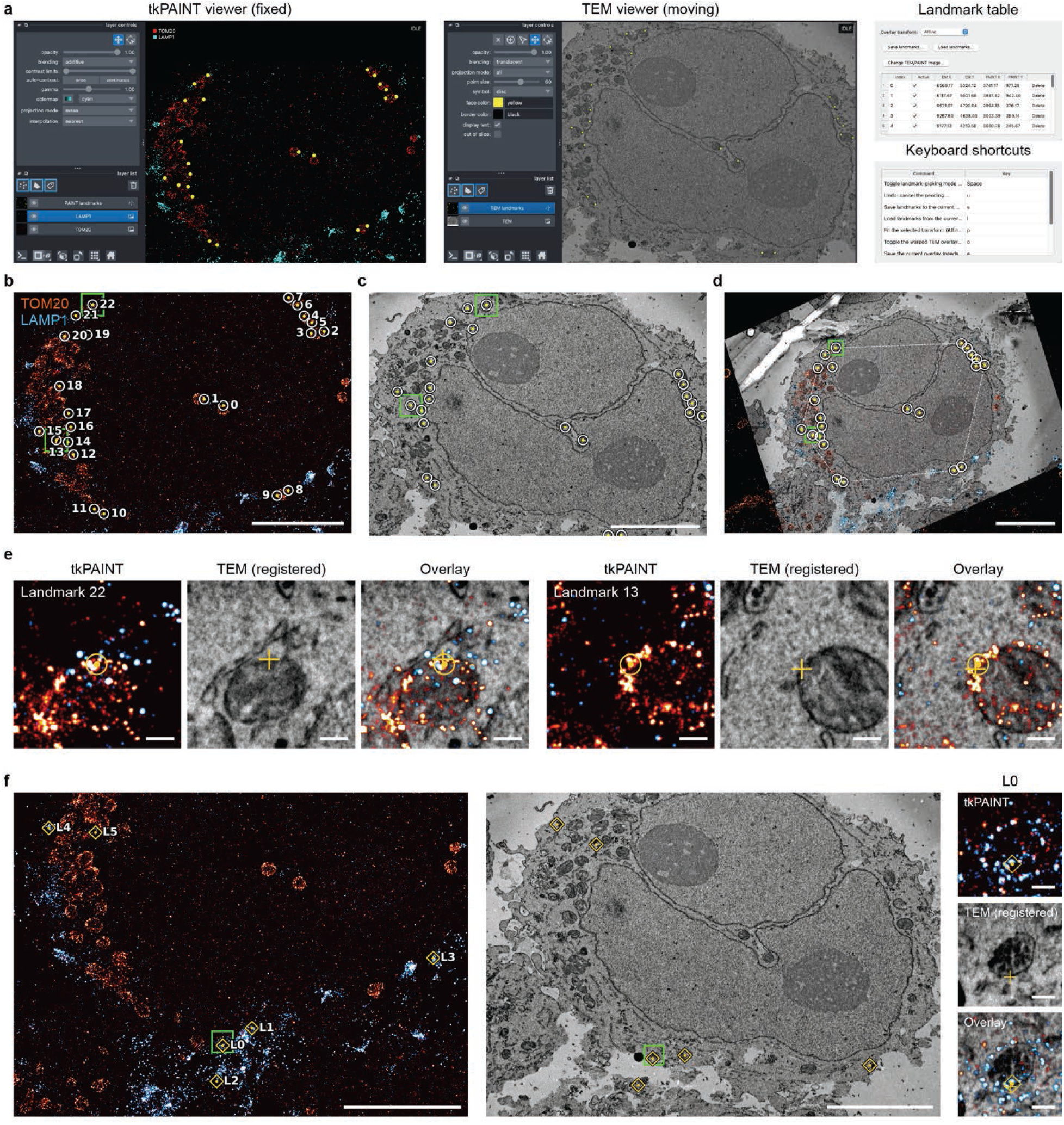
Landmark-based registration of the cell shown in Fig. 1b. **a,** rePAlNTer interface in napari, showing the tkPAlNT image used as the fixed reference (left), the TEM image to be aligned (middle), and the landmark table (right). **b,** tkPAlNT image of TOM20 (orange) and LAMP1 (cyan) in the region shown in Fig. 1b. Numbered white circles mark the 23 landmarks placed on mitochondrial membranes. Green rings in **b-d** and **f** indicate the enlarged regions in **e** and **f**. **c,** TEM image of the same region showing the corresponding landmarks. **D,** Overlay of the registered TEM and tkPAlNT images. The TEM image was aligned to tkPAlNT using an affine transformation fitted to the 23 TOM20 landmarks. The dashed line outlines the convex hull of the TOM20 landmarks. **e,** Enlarged regions of TOM20 tkPAlNT image, registered TEM image, and overlay. Circles indicate the position selected in tkPAlNT and crosses indicate the corresponding TEM positions after registration. The distances between the markers represent the registration residuals (37.2 nm for landmark 22, 38.3 nm for landmark 13), which were closest to the median. **f,** Six landmarks on LAMP1-positive organelles (yellow diamonds, L0–L5) in the tkPAINT (left) and TEM (right) images. These landmarks were excluded from the TOM20-based fit and used as independent test points for TRE, and separately as fitting landmarks for the LAMP1 transformation used to estimate ε. The enlarged images on the right show landmark L0 on an endosome within the region marked by the green square (tkPAINT, registered TEM, and overlay, from top to bottom). The registration error at L0 was 31.2 nm, with the median of 41.1 nm across all six test landmarks. Scale bars, 5 µm (**b-d**, **f** left and middle) and 0.2 µm (**e**, **f** right).

**Supplementary Fig. 3.**
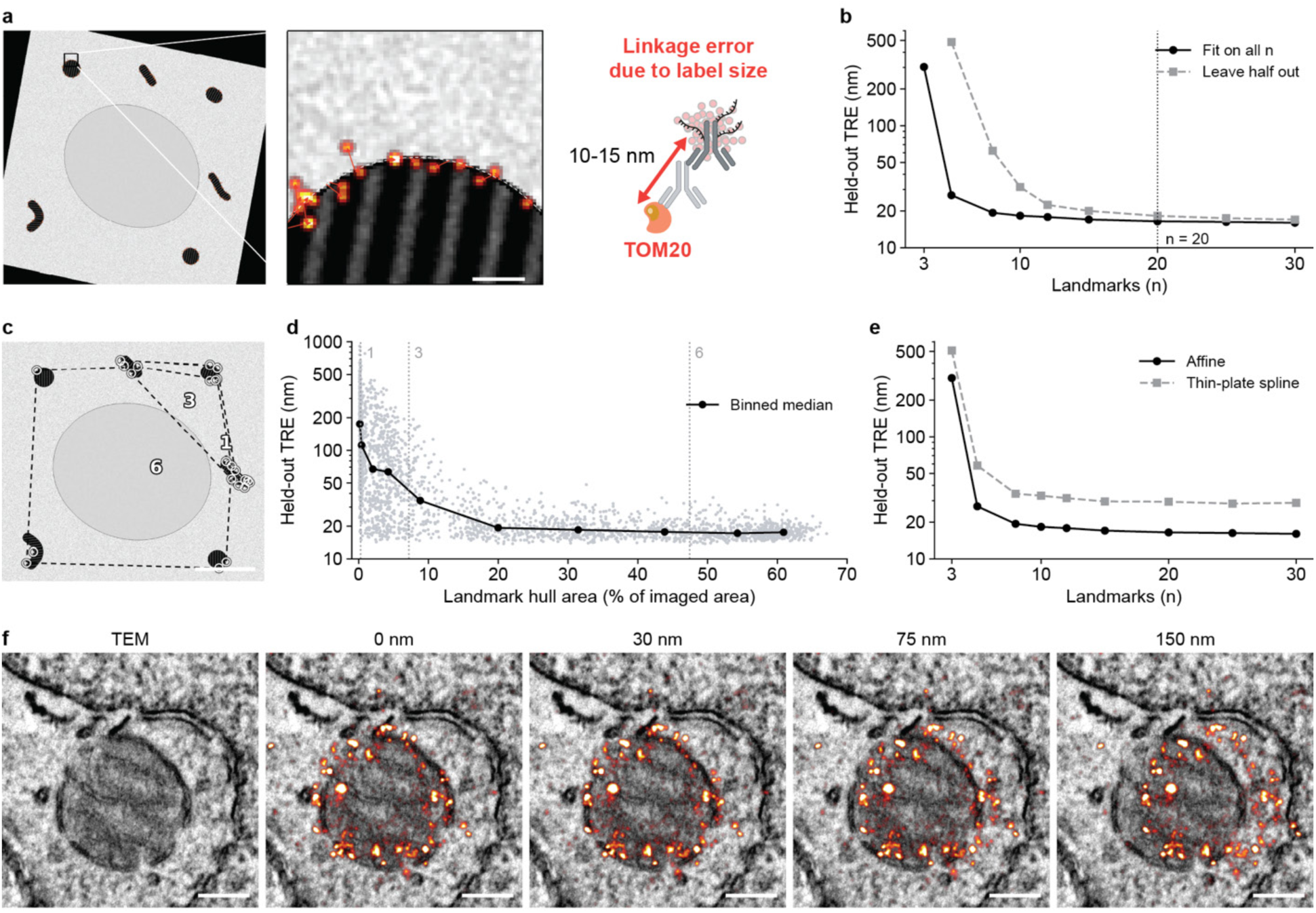
Synthetic benchmarking of landmark registration accuracy. **a**, Simulated TEM and tkPAINT overlay of a cell containing six mitochondria (left), with the boxed region enlarged (middle). The dashed white line marks the simulated mitochondrial membrane. Thin red lines indicate the displacement of individual tkPAINT localizations from their antigen positions. A 12-nm displacement in a random direction was used to represent antibody linkage error, as illustrated schematically on the right. **b,** Target registration error (TRE) measured on points excluded from fitting, plotted against the number of selected landmarks (n). For each landmark count, 200 trials were performed using landmarks sampled from 10 simulated mitochondria. The black curve shows the error when all selected landmarks were used for fitting and the remaining membrane points for testing. The gray curve shows the leave-half-out residual, obtained by fitting half of the selected landmarks and testing on the other half, and began to plateau at approximately 20 landmarks (dotted line), supporting our choice of at least 20 landmarks per experimental cell. **c,** Three examples of nine landmarks (white circles) distributed across one, three or six mitochondria. Dashed outlines indicate the convex hull of each landmark set. **d,** Held-out TRE plotted against the percentage of the imaged area covered by the landmark convex hull. Each gray point represents one of 2,500 sets of nine landmarks, with TRE measured on a separate mitochondrion. The black line shows the median error in each bin, and the dotted lines indicate the three examples in **c**. Median error decreased from 136 nm for convex hulls covering less than 1% of the imaged area to 18 nm for those covering more than 20%. **e,** Comparison of affine (black) and thin-plate spline (gray) registration using all selected landmarks, with testing as in the black curve in **b**. Affine registration gave lower errors at all landmark counts, consistent with the affine transformation used in the simulation. **f,** TEM image of a mitochondrion from the cell in Fig. 1b, shown alone and overlaid with TOM20 tkPAINT. The 0 nm panel shows the registered overlay without any additional shift. The remaining panels show the effect of shifting the tkPAINT image horizontally by 30, 75 or 150 nm, illustrating the magnitude of the registration measures reported in Fig. 1c and Supplementary Note 2. Scale bars, 50 nm (**a**, enlargement), 1 µm (**c**) and 0.2 µm (**f**).

**Supplementary Fig. 4.**
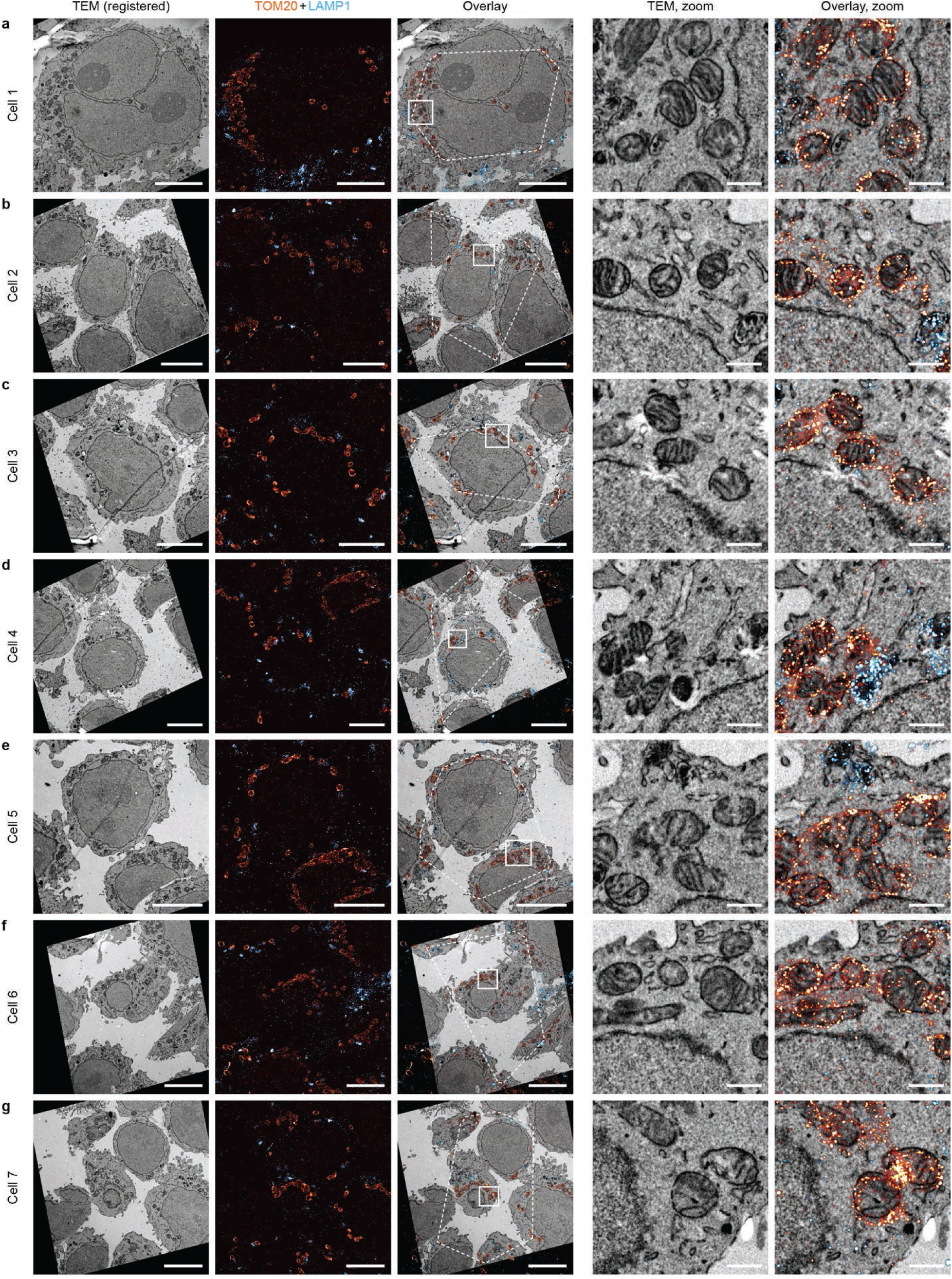
Correspondence between TOM20 tkPAINT signal and mitochondrial ultrastructure in the seven cells used to assess registration accuracy. a-g, One row per cell (Fig. 1c and Supplementary Table 8). Each TEM image was registered to the corresponding tkPAINT image using an affine transformation fitted to 21-25 landmarks on mitochondrial membranes (Supplementary Note 2). From left to right, each row shows the registered TEM image, the tkPAINT image of TOM20 (orange) and LAMP1 (cyan), and their overlay, followed by an enlarged TEM view of the white boxed region and the corresponding overlay. The dashed outline in the overview overlay marks the convex hull of the landmarks. The same tkPAINT display range was used for all seven cells and for Supplementary Fig. 2. Scale bars, 5 µm (overviews) and 0.5 µm (enlarged views).

**Supplementary Fig. 5.**
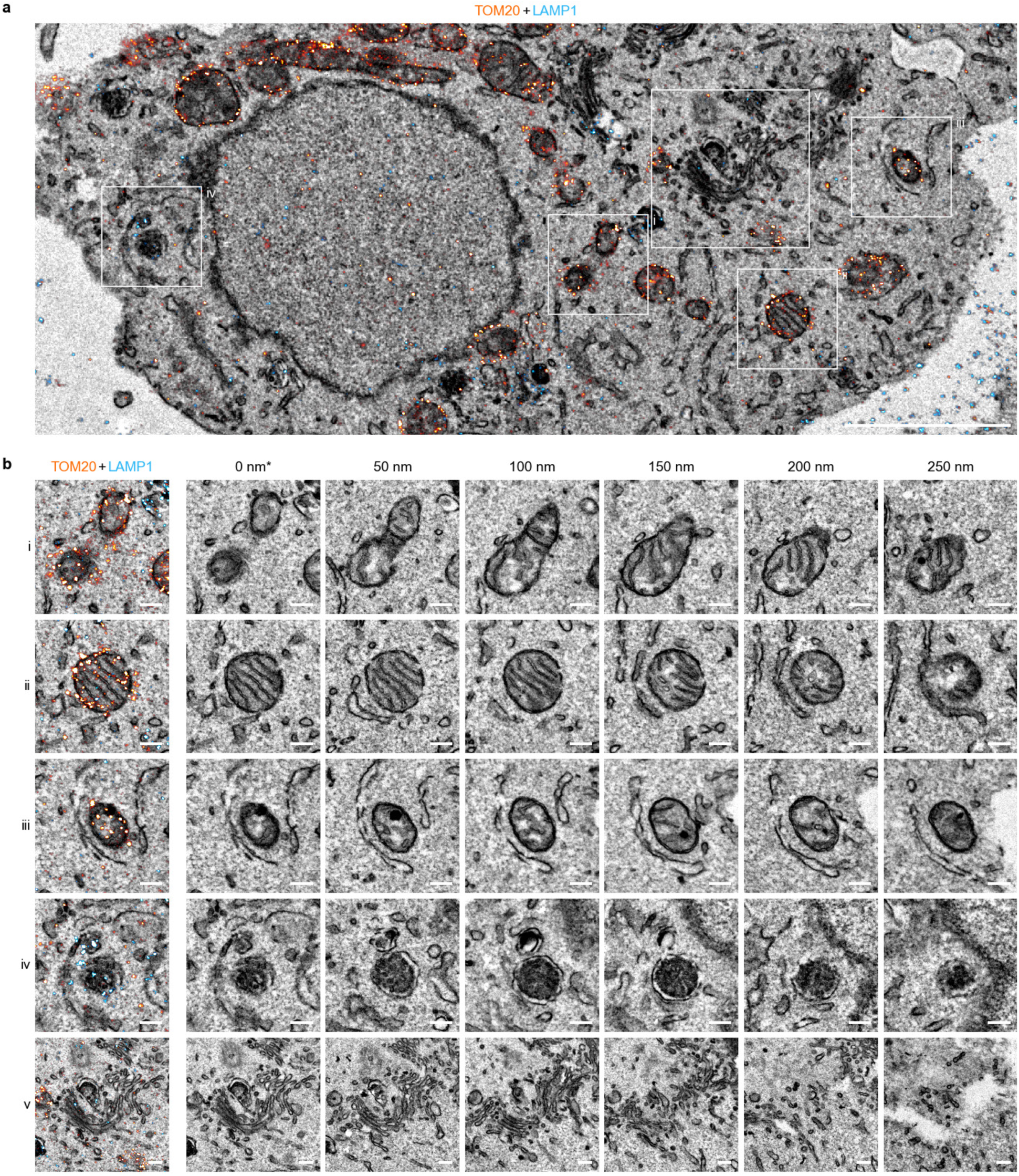
Comparison of tkPAINT signal with organelles across six consecutive ultrathin sections. **a**, TEM image overlaid with tkPAINT signal for TOM20 (orange) and LAMP1 (cyan). The same cell is shown in Supplementary Fig. 4f. The TEM image was registered to tkPAINT using an affine transformation fitted to 24 landmarks. White boxes mark the regions enlarged in **b**. **b,** Each row shows a mitochondrion (i–iii), a LAMP1-positive multivesicular body (iv) or a Golgi stack (v). The first column shows the registered TEM image overlaid with tkPAINT, and the second shows the same TEM image without the overlay (50 nm). This image and the five columns to its right show six consecutive 50 nm sections, labeled by their nominal distance from the registered section. Serial TEM images were acquired at 9,300×, aligned in Amira, and mapped to the TEM image used for tkPAlNT registration by affine feature matching. The series illustrates how organelle profiles change with section depth, whereas tkPAlNT projects the signal from the TlRF−illuminated portion of the cryosection onto a single plane (Supplementary Note 2).

**Supplementary Fig. 6.**
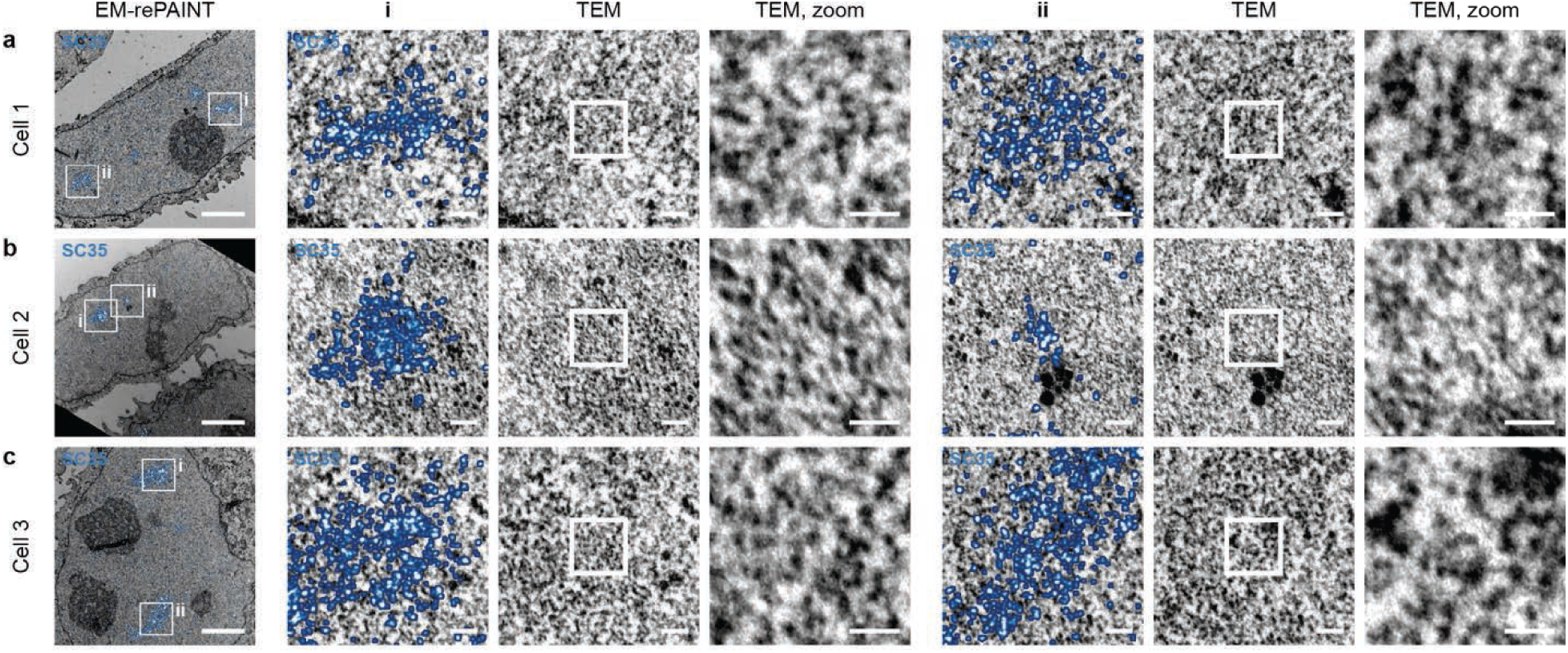
SC35 localizations correspond to interchromatin granule clusters. **a-c**, Three cells from the SC35 tkPAINT dataset, one per row. The leftmost image in each row shows SC35 tkPAINT localizations (blue) overlaid on the registered TEM image of the nucleus. White boxes i and ii mark two nuclear speckles. For each speckle, the images show the SC35 overlay, the corresponding TEM image, and a higher−magnification TEM view of the black−boxed region (left to right). The TEM enlargements show electron−dense granules connected by fibrillar material, consistent with interchromatin granule clusters (IGCs). Granule diameters were measured on the original, higher−magnification TEM images (23.3 ± 1.5 nm; Fig. 2e). Scale bars, 2 μm (nuclear overviews), 200 nm (speckle overlays and corresponding TEM images), and 100 nm (TEM zoom−ins).

**Supplementary Fig. 7.**
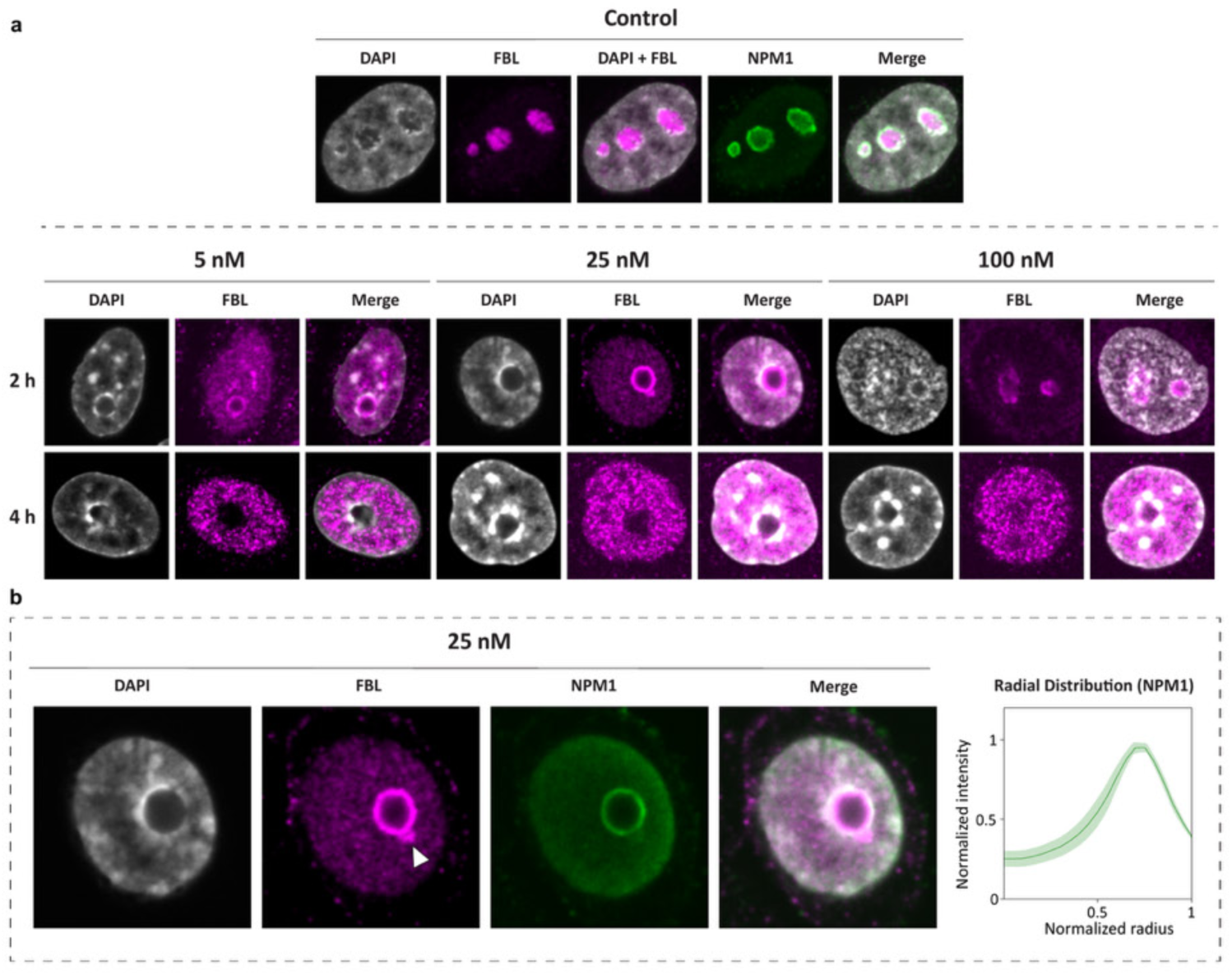
Fibrillarin redistribution after actinomycin D treatment and NPM1 distribution in whole-cell immunofluorescence. **a**, Confocal images of untreated cells (top) and cells treated with 5, 25 or 100 nM actinomycin D (ActD) for 2 or 4 h (below). The untreated control shows DAPI, fibrillarin (FBL, magenta), nucleophosmin (NPM1, green) and merged images. In untreated nucleoli, FBL forms compact foci, but redistributes toward the nucleolar periphery to form caps under several treatment conditions. Treatment with 25 nM ActD for 2 h was selected for the EM-rePAINT experiments in Fig. 4. **b,** Whole-cell immunofluorescence images following treatment with 25 nM ActD for 2 h, showing DAPI, FBL, NPM1, the merged image, and the radial NPM1 fluorescence profile (left to right). The arrowhead indicates peripheral FBL accumulation. NPM1 fluorescence is low at the nucleolar center, peaks near the periphery at a normalized radius of approximately 0.7, and then decreases. In the corresponding EM-rePAINT experiments, NPM1 signal was detected throughout the retained granular component (Fig. 4e–g).

**Supplementary Fig. 8.**
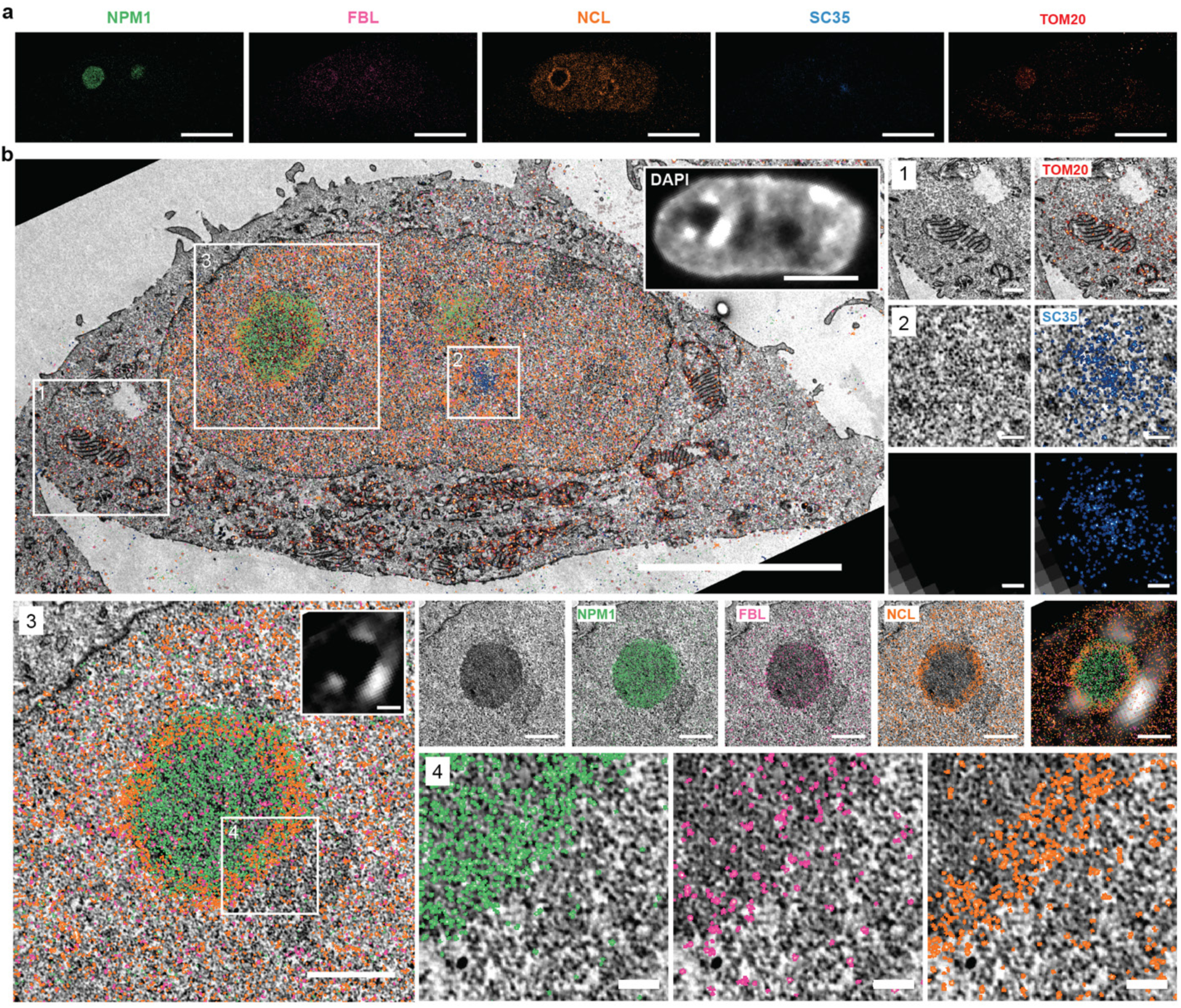
5-plex EM-rePAINT of a single actinomycin D-treated cell. **a**, Individual tkPAINT channels of nucleophosmin (NPM1, green), fibrillarin (FBL, pink), nucleolin (NCL, orange), SC35 (blue), and TOM20 (red), each shown alone, for the same cell as **b**. **b,** A TEM image of the cell is overlaid with tkPAINT localizations of nucleophosmin (NPM1, green), fibrillarin (FBL, pink), nucleolin (NCL, orange), SC35 (blue), and TOM20 (red). The TOM20 round was imaged after the four-plex round using a secondary antibody that also recognizes the earlier nucleolar primary antibodies, so TOM20 signal at the nucleolus (box 4) reflects this by design, providing an independent check of the registration (Methods). The corresponding DAPI image is shown at the top right. White boxes 1, 2, and 3 mark a mitochondrion, a nuclear speckle, and a nucleolus, respectively, and indicate the regions shown at higher magnification. Box 4 shows a further zoom-in of the nucleolar boundary, revealing the NCL ring. Scale bars, 5 µm (**a**, **b**; whole cell), 500 nm (1, mitochondrion), 200 nm (2, top speckle image), 500 nm (2, bottom speckle image), 1 µm (3, nucleolus), and 200 nm (4, zoom on nucleolar boundary).

**Supplementary Fig. 9.**
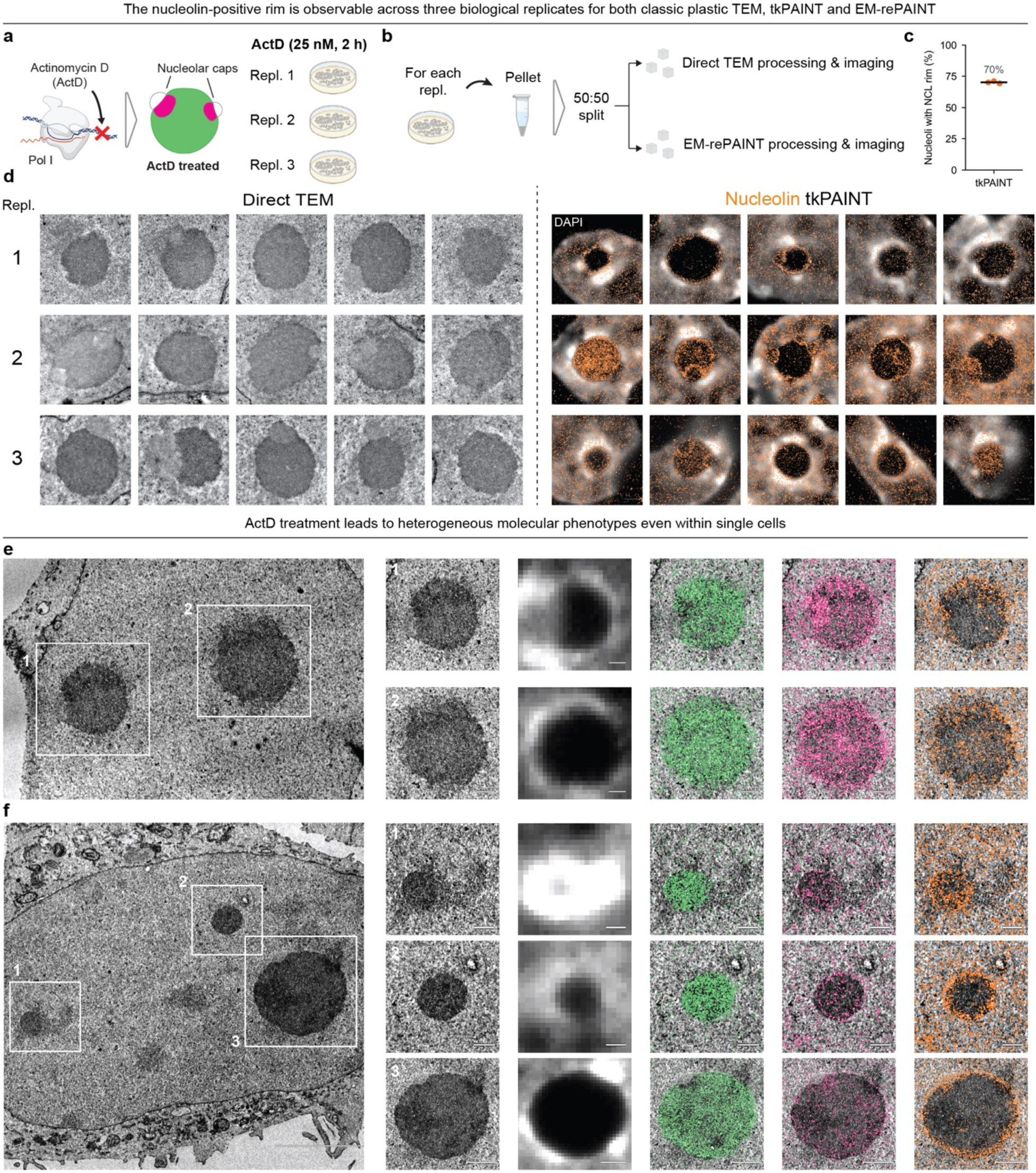
Peripheral nucleolin enrichment across biological replicates and variation among nucleoli within the same cell. **a**, Schematic of RNA polymerase I (Pol I) inhibition by actinomycin D (ActD) and the formation of peripheral nucleolar caps (magenta). Cells from three independent biological replicates were treated with 25 nM ActD for 2 h. **b,** For each replicate, the cell pellet was divided into two equal portions for conventional TEM and EM-rePAINT. **c,** Percentage of nucleoli with NCL rim in tkPAINT images. Corresponding DAPI image enabled identification of nucleoli and the presence of the rim was identified by eye. Dots show individual biological replicates (n=3; 7/10, 22/31, and 18/26 nucleoli with a rim). The black line is the mean of the replicates (70 ± 1%, mean ± s.d.). In total, 47 of 67 nucleoli had an NCL rim. **d,** Each row shows one biological replicate, with TEM images of five representative nucleoli on the left and nucleolin (NCL) tkPAINT localizations (orange) overlaid on DAPI (gray) for five other nucleoli on the right. Electron-dense peripheral rims in TEM and peripheral NCL enrichment in tkPAINT were observed in all three replicates. **e-f,** EM-rePAINT images of two ActD-treated cells. TEM overviews show the positions of two nucleoli in the first cell (**e**) and three in the second (**f**). For each boxed nucleolus, the images show TEM alone, DAPI, and separate overlays of nucleophosmin (NPM1, green), fibrillarin (FBL, magenta) and NCL (orange) on the registered TEM image (left to right). Nucleoli with irregular, poorly defined boundaries in TEM show diffuse NCL localization without a distinct peripheral rim, as seen in nucleolus 2 in **e**. In contrast, nucleoli with well-defined, electron-dense boundaries show a distinct rim of peripheral NCL enrichment in nucleoli 2 and 3 in **f**. Scale bars, 2 µm (**e**, overview), 5 µm (**f**, overview), 0.5 µm (**e** and **f**, nucleoli 1 and 2) and 1 µm (**f**, nucleolus 3).

**Supplementary Fig. 10.**
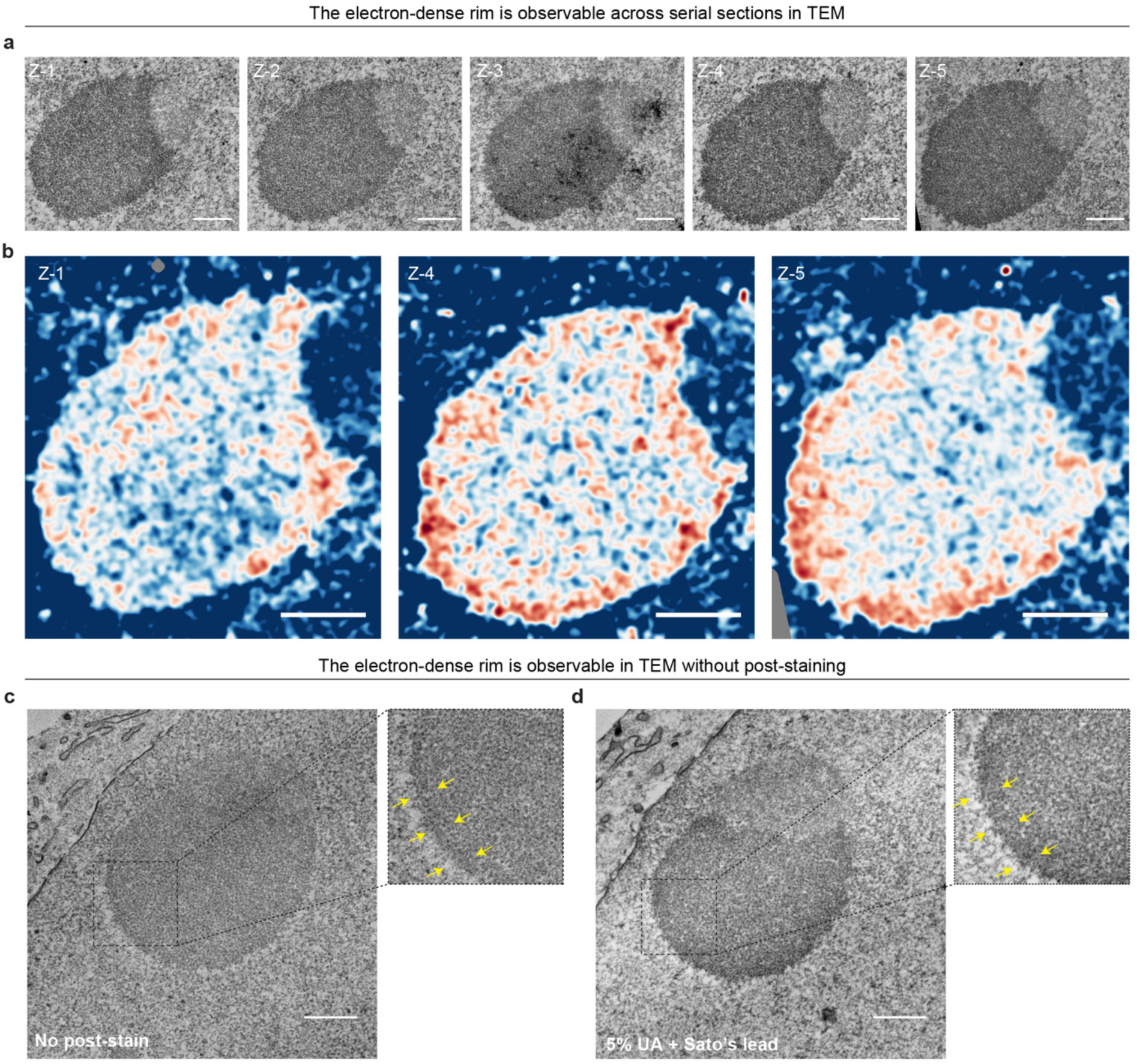
The electron-dense peripheral layer associated with NCL is visible across serial sections and without post-staining. **a**, TEM image of five consecutive 50 nm TEM sections through the nucleolus (Z-1 to Z-5), all post-stained with 5% uranyl acetate and Sato’s lead, as described in the Methods. Z-4 is the section used for the overlay in Fig. 4. The electron-dense layer is visible in all five sections, although its shape and prominence vary with section. **b,** Contrast-enhanced TEM images of Z1, Z4, and Z5 show strong prevalence of ring throughout 50 nm sections. **c,** TEM image of a 50 nm section through the nucleolus imaged without post-staining. Inset shows the boxed region at higher magnification. The yellow arrowhead marks the electron-dense peripheral layer, visible even without post-staining. Scale bar, 500 nm. **d,** TEM image of the next consecutive 50 nm section through the same nucleolus, post-stained with 5% uranyl acetate and Sato’s lead. Inset shows the boxed region at higher magnification. The yellow arrowhead marks the electron-dense peripheral layer, more prominent with post-staining. Scale bar, 500 nm.

**Supplementary Fig. 11.**
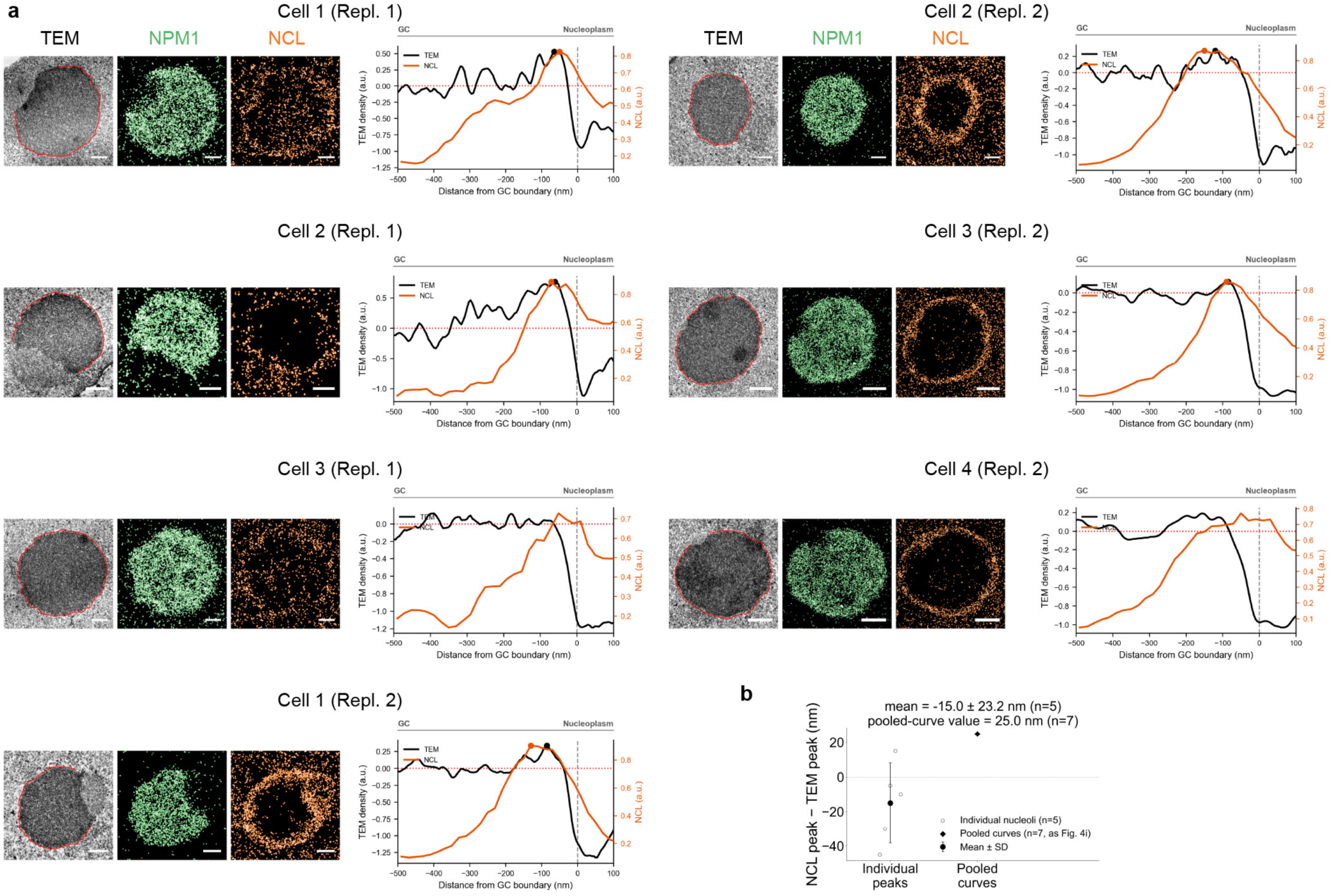
Individual paired TEM/NCL interface profiles and peak-position variability underlying Fig. 4i. **a,** For each of the seven nucleoli pooled in Fig. 4i, TEM image with the manually traced GC boundary (red), NPM1 and nucleolin (NCL) tkPAINT localizations, and the resulting TEM electron density and NCL localization density profiles as a function of distance from the GC boundary, shown individually rather than pooled. Filled circles mark the TEM and NCL peak positions nearest the GC boundary; two nucleoli (Cell 3, repl. 1 and Cell 4, repl. 2) lack a single, clearly defined TEM peak near the boundary and are shown without peak markers. **b,** Peak-position offset (NCL peak − TEM peak) for the five nucleoli with an unambiguous individual peak (mean ± s.d.), compared with the offset obtained when the TEM and NCL curves are averaged across all seven nucleoli first, as in Fig. 4i.

**Supplementary Fig. 12.**
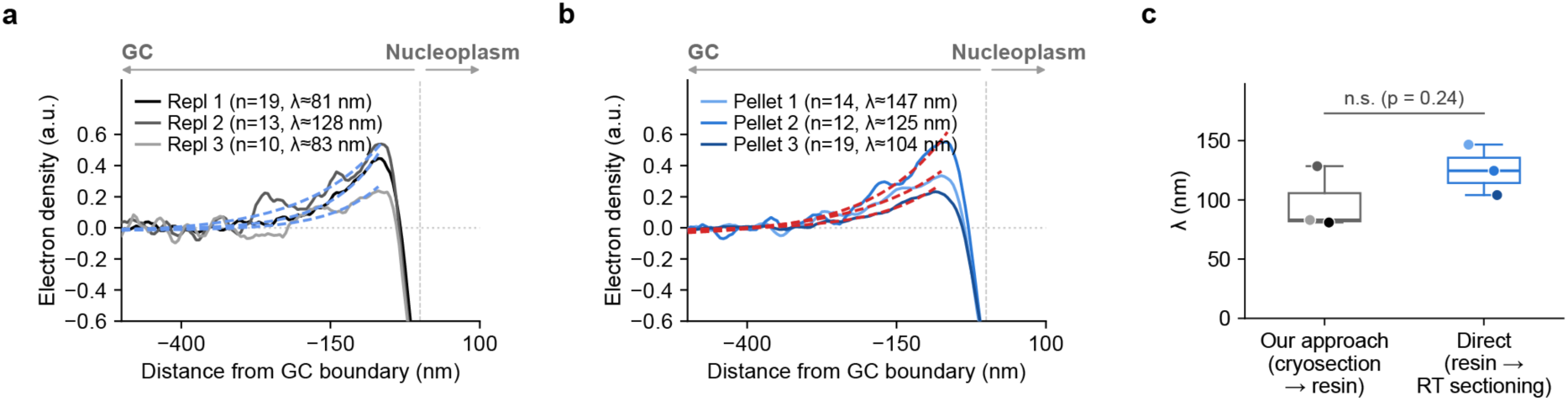
Electron density across the GC-chromatin interface in cryosectioned and conventionally resin-embedded TEM-only datasets, and comparison of their fitted length scales. a, Electron density across the GC-chromatin interface in ActD-treated nucleoli from the TEM-only cryosections dataset (three biological replicates; n=19, 13 and 10 nucleoli; reproduced from Fig. 4k), with per-replicate fitted exponential curves (dashed; λ ≈ 81, 128 and 83 nm). b, As in a, for conventionally prepared, resin-embedded HeLa cell pellets, without cryosectioning or tkPAINT (three biological replicates; n=14, 12 and 19 nucleoli), confirming the peripheral electron-dense layer independently of both the paired EM-rePAINT (Fig. 4i) and TEM-only cryosections (a) datasets; per-replicate fitted exponential curves (dashed; λ ≈ 147, 125 and 104 nm). c, Fitted exponential length scales (λ) for the three replicates in each dataset (a, b), shown as box plots with individual replicate values overlaid; the two preparations showed comparable characteristic length scales (mean ± s.d.: 97.5 ± 26.9 nm vs. 125.1 ± 21.3 nm; Welch’s t-test, p=0.24).

**Supplementary Table 1.** Prior SMLM–CLEM implementations (non-exhaustive list of examples)

| **SMLM method** | **EM sample preparation** | **EM method** | **Sample** | **Localization precision** | **Registration metric** | **Targets per specimen** | **References** |
|---|---|---|---|---|---|---|---|
| PALM / iPALM | Tokuyasu cryosections | TEM, FIB-SEM, SEM | Mammalian cells | ≈2–25 nm (study-wide)<sup>88</sup>; ≈20 nm<sup>89</sup> | <30 nm lateral; <10 nm locally (fiducial residuals)<sup>89</sup> | 1–2 | Betzig et al. 2006<sup>88</sup>; Kopek et al. 2012<sup>89</sup>; Kopek et al. 2013<sup>14</sup> |
| PALM / SMLM | Acrylic resin sections | TEM / SEM | Cells; C. elegans | 12 nm (calculated)<sup>90</sup>; ≈17 nm<sup>91</sup> | — | 1 | Watanabe et al. 2011<sup>90</sup>; Johnson et al. 2015<sup>91</sup>; Paez-Segala et al. 2015<sup>92</sup>; Peddie et al. 2017<sup>93</sup> |
| STORM / GSDIM | Tokuyasu cryosections; coating or stabilization | Platinum replica TEM / SEM | Cells; Tissues | — | — | 1–2 | Suleiman et al. 2013<sup>94</sup>; Mateos et al. 2016<sup>95</sup>; Mateos et al. 2017<sup>96</sup>; Mateos et al. 2018<sup>97</sup> |
| Multicolor SMLM | Tokuyasu; UA/MC | TEM / ET | HeLa cells | — | 39.4 ± 19.3 nm (lateral overlay) | 3 | Franke et al. 2019<sup>17</sup> |
| iPALM / STORM | Unroofing; platinum replicas | TEM / ET | Membrane sheets; neurons | — | 3.6–10.1 nm (mean fiducial errors)<sup>98</sup> | 1 verified; 19 across study | Sochacki et al. 2014<sup>98</sup>; Sochacki et al. 2017<sup>99</sup>; Vassilopoulos et al. 2019<sup>100</sup> |
| iPALM / STORM | Dried, coated or graphene-encapsulated specimens; resin in some arms | TEM / SEM | Cells; nuclear envelopes | 6.41 ± 0.03 nm (fit SD ± SEM)<sup>101</sup> | <20 nm (NPC overlay)<sup>101</sup>; 1.3–3.3 nm (correlation peak offsets)<sup>102</sup> | 1–2 | Löschberger et al. 2014<sup>101</sup>; Van Engelenburg et al. 2014<sup>103</sup>; Kim et al. 2015<sup>102</sup>; Wojcik et al. 2015<sup>104</sup> |
| dSTORM | Resin sections after freeze substitution | TEM / ET | Cells; kidney | 16–17 nm<sup>8</sup> | ≈25 nm (structural distance)<sup>8</sup>; 40–60 nm (eC-CLEM)<sup>105</sup> | 1 | Perkovic et al. 2014<sup>8</sup>; Andrian et al. 2023<sup>105</sup>; Birtasu et al. 2024<sup>106</sup> |
| Cryo-PALM / SMLM | Vitrified cells or sections | Cryo-ET | Bacteria; mammalian cells | 7.4–33 nm (reported lateral/panel values)<sup>107–111</sup> | ≈12 nm (fiducials)<sup>108</sup>; ≈30 nm (relative lateral error)<sup>110</sup> | 1 | Chang et al. 2014<sup>107</sup>; Liu et al. 2015<sup>108</sup>; Tuijtel et al. 2019<sup>109</sup>; Dahlberg et al. 2020<sup>110</sup>; Dahlberg et al. 2022<sup>111</sup>; Mojiri, Dobbs et al. 2026*<sup>112</sup> |
| Cryo-SMLM | HPF; freeze substitution; epoxy | FIB-SEM | Mammalian cells | — | 89 nm median ε; 27 nm local | 2 | Hoffman et al. 2020<sup>16</sup> |
| Dual-color cryo-SMLM | Vitrified cells | Cryo-ET | U2OS cells | — | 23.2 / 30.6 nm (fluorescence-to-filament distances) | 2 | Last et al. 2025<sup>113</sup> |
| tomoSTORM | Serial in-resin sections | SEM | Cells; neurons | — | — | 1 | Lumkwana et al. 2025*<sup>114</sup> |
| On-lamella cryo-SMLM | Vitrification; cryo-FIB / lift-out | Cryo-ET | Fibroblasts; plant leaf | 7.7 / 21.1 nm | — | 1 | Falckenhayn et al. 2026*<sup>115</sup> |
| **This work:**<br>**EM-rePAINT**<br>DNA-PAINT (tkPAINT<sup>30</sup>) | 500 nm Tokuyasu; post-LM contrasting, epoxy and resectioning | TEM | HeLa cells | 2-4 nm (NeNA) | ε 30.7 ± 12.3 nm | 5 endogenous proteins | EM-rePAINT (this work) |

**Supplementary Table 2.** Established capabilities of DNA-PAINT.

| **Capability** | **Demonstrated capabilities** | **Approach** | **Representative references** |
|---|---|---|---|
| Spatial resolution | Single-protein-scale resolution across cells and tissues<br>Compatibility with complementary Ångström-scale capable super-resolution modalities | DNA-PAINT; tkPAINT<br>RESI; MINFLUX | Schnitzbauer et al. 2017<sup>21</sup>; Schlichthaerle et al. 2019<sup>23</sup>; Strauss et al. 2018<sup>22</sup>; Narayanasamy et al. 2019<sup>116</sup>, Stein et al. 2025<sup>30</sup>;<br>Reinhardt et al. 2023<sup>117</sup>; Masullo et al. 2025<sup>118</sup>; Ostersehlt et al. 2022<sup>119</sup>; Sahl et al. 2024<sup>120</sup> |
| Multiplexing | Sequential imaging of up to 30 protein targets in cells; expanded repertoires of orthogonal DNA sequences or adapters<br>Combinatorial and kinetic encoding of molecular identities, including 124-plex barcoding on DNA nanostructures with superlinear scaling of addressable targets<br>Spectral demixing or fluorescence lifetime discrimination | Exchange-PAINT; SUM-PAINT; FLASH-PAINT<br>Kinetic barcoding; Decode-PAINT; Combi-PAINT<br>SD-DNA-PAINT; FL-PAINT | Jungmann et al. 2014<sup>24</sup>; Unterauer et al. 2024<sup>25</sup>; Schueder et al. 2024<sup>26</sup>; Rahman et al. 2025<sup>27</sup>; Banerjee et al. 2026<sup>121</sup><br>Wade et al. 2019<sup>122</sup>; Passera et al. 2026*<sup>123</sup>; Steen et al. 2026* <sup>124</sup><br>Gimber et al. 2022<sup>125</sup>; Oleksiievets et al. 2022<sup>126</sup> |
| Quantitative imaging and counting | Molecular counting of target stoichiometries and molecular abundance | qPAINT; lbFCS+; BaGoL; blinx | Jungmann et al. 2016<sup>127</sup>; Stein et al. 2021<sup>84</sup>; Fazel et al. 2022<sup>128</sup>; Hillsley et al. 2025<sup>129</sup> |
| Target and labeling versatility | Target molecules: proteins, DNA, RNA and glycans<br>Labeling strategies: compatibility with diverse affinity probes, genetically encoded tags and direct chemical labeling | Affinity-based recognition; sequence-specific hybridization; metabolic labeling<br>Antibodies, nanobodies, affimers, aptamers, lectins; peptide and fluorescent protein tags; genetic tags; genetic code expansion; bioorthogonal chemistry | Jungmann et al. 2014<sup>24</sup>; Beliveau et al. 2015<sup>130</sup>; Schueder et al. 2017<sup>131</sup>; Rahman et al. 2025<sup>27</sup>; Masullo et al. 2025<sup>118</sup>; Passera et al. 2026*<sup>123</sup><br>Nikić et al. 2016<sup>132</sup>; Strauss et al. 2018<sup>22</sup>; Schlichthaerle et al. 2018<sup>133</sup>; Schlichthaerle et al. 2019<sup>23</sup>; Sograte-Idrissi et al. 2019<sup>77</sup> |

\*Asterisks indicate preprints.

**Supplementary Table 3.** Tokuyasu-based CLEM workflows.

| **Post-LM preparation** | **LM method** | **Initial cryosection thickness** | **EM method** | **References** |
|---|---|---|---|---|
| Direct: UA/MC* | Conventional fluorescence / IF | Ultrathin to 200 nm | TEM / STEM / SEM | Vicidomini et al. 2008<sup>10</sup>; Oorschot et al. 2014<sup>134</sup>; Loussert Fonta et al. 2015<sup>135</sup>; Oorschot et al. 2021<sup>6</sup>; van der Beek et al. 2021<sup>7</sup> |
| Direct: UA/MC | iPALM / SIM / multicolor SMLM | 150-750 nm | TEM / ET / FIB-SEM | Kopek et al. 2012<sup>89</sup>; Müller et al. 2017<sup>136</sup>; Franke et al. 2019<sup>17</sup> |
| Direct: MC with metal coating | GSDIM / chip-TIRF / MUSICAL | Ultrathin; 110 nm in<sup>137</sup> | SEM | Mateos et al. 2016<sup>95</sup>; Mateos et al. 2017<sup>96</sup>; Villegas-Hernández et al. 2022<sup>137</sup> |
| Direct: alternative stabilization | PALM / GSDIM | 100-110 nm | SEM | Kopek et al. 2013<sup>14</sup>; Mateos et al. 2018<sup>97</sup> |
| Direct: vitrified labeled sections | Cryogenic fluorescence | Ultrathin | Cryo-ET | Bos et al. 2014<sup>138</sup> |
| Resin: epoxy and resectioning | Confocal IF | 0.5-2 µm | TEM / BSE-SEM | Kusumi et al. 2018<sup>34</sup>; Kim et al. 2021<sup>139</sup> |
| Resin: epoxy and resectioning | Fluorescence check / immuno-EM | 6–8 µm | Serial BSE-SEM | Koga et al. 2026<sup>140</sup> |
| Resin: epoxy and resectioning | Confocal IF | 2 µm | TEM | Lee et al. 2026<sup>141</sup> |
| Resin: epoxy and resectioning | Exchange-tkPAINT | 500 nm | TEM/Serial TEM | EM-rePAINT (this work) |

\*UA/MC, uranyl acetate–methylcellulose.

**Supplementary Table 4.** Imaging parameters for tkPAINT datasets.

| **Figure** | **Sample** | **Labeling** | **Imager** | **Laser power objective (mW)** | **Exposure time (ms)** | **Frames** | **NeNA (nm)** |
|---|---|---|---|---|---|---|---|
| **Exchange-tkPAINT of TOM20 and LAMP1 (mitochondria, lysosomes)** |  |  |  |  |  |  |  |
| Fig. 1b-c; Supplementary Fig. 2, 3f, 4, 5 | HeLa, cryosection 500 nm | [mouse α-TOM20 + 2ry α-mouse-P1] | P1 | 10 (40%) | 200 | 5,000 | 4.3 |
| Fig. 1b-c; Supplementary Fig. 2, 4, 5 | HeLa, cryosection 500 nm | [rabbit α-LAMP1 + 2ry α-rabbit-Pm2] | Pm2 | 10 (40%) | 200 | 5,000 | 4.3 |
| **Exchange-tkPAINT of SC35 and Pol II S5p (second TIRF microscope)** |  |  |  |  |  |  |  |
| Fig. 2b | HeLa, cryosection 500 nm | [mouse α-SC35 + 2ry α-mouse-P1] | P1 | 10 (35%) | 49 | 10,000 | 6.0 |
| Fig. 2b | HeLa, cryosection 500 nm | [rabbit α-Pol II S5p + 2ry α-rabbit-P3] | P3 | 10 (35%) | 49 | 10,000 | 4.7 |
| **tkPAINT of SC35** |  |  |  |  |  |  |  |
| Supplementary Fig. 6; Fig. 2c-d | HeLa, untreated | mouse α-SC35 + 2ry α-mouse-P1 | P1 | 10 (45%) | 150 | 6,000 | 3.9 |
| **5-plex Exchange-tkPAINT, untreated, dataset 1** |  |  |  |  |  |  |  |
| Fig. 4b-c, e, g | HeLa, untreated | rabbit α-NCL + Nb α-rabbit-R2; pre-incubated, 1:2.5 each | R2 | 10 (35%) | 150 | 6,000 | 4.1 |
| Fig. 4b-c, e, g | HeLa, untreated | rabbit α-FBL + Nb α-rabbit-R3 | R3 | 10 (35%) | 150 | 6,000 | 3.6 |
| Fig. 4g; 3e-f | HeLa, untreated | mouse α-NPM1 + Nb α-mouse-R4 | R4 | 10 (35%) | 150 | 6,000 | 3.6 |
| — | HeLa, untreated | mouse α-SC35 + 2ry α-mouse-P1 | P1 | 10 (35%) | 150 | 6,000 | 2.7 |
| — | HeLa, untreated | mouse α-TOM20 + Nb α-mouse-R1 | R1 | 10 (35%) | 150 | 6,000 | 3.3 |
| **5-plex Exchange-tkPAINT, ActD, dataset 1** |  |  |  |  |  |  |  |
| Fig. 4b, d, f, g | HeLa, ActD | rabbit α-NCL + Nb α-rabbit-R2; pre-incubated, 1:2.5 each | R2 | 10 (35%) | 150 | 6,000 | 3.9 |
| Fig. 4b, d, f, g | HeLa, ActD | rabbit α-FBL + Nb α-rabbit-R3 | R3 | 10 (35%) | 150 | 6,000 | 3.0 |
| Fig. 4b, d, f, g; 3k | HeLa, ActD | mouse α-NPM1 + Nb α-mouse-R4 | R4 | 10 (35%) | 150 | 6,000 | 3.4 |
| — | HeLa, ActD | mouse α-SC35 + 2ry α-mouse-P1 | P1 | 10 (35%) | 150 | 6,000 | 7.4 |
| — | HeLa, ActD | mouse α-TOM20 + Nb α-mouse-R1 | R1 | 10 (35%) | 150 | 6,000 | 4.6 |
| **5-plex Exchange-tkPAINT, ActD, dataset 2** |  |  |  |  |  |  |  |
| Fig. 4d, g; Supplementary Fig. 8 | HeLa, ActD | rabbit α-NCL + Nb α-rabbit-R2; pre-incubated, 1:2.5 each | R2 | 10 (35%) | 150 | 6,000 | 4.6 |
| Fig. 4d, g; Supplementary Fig. 8 | HeLa, ActD | rabbit α-FBL + Nb α-rabbit-R3 | R3 | 10 (35%) | 150 | 6,000 | 3.5 |
| Fig. 4d, g; Supplementary Fig. 8 | HeLa, ActD | mouse α-NPM1 + Nb α-mouse-R4 | R4 | 10 (35%) | 150 | 6,000 | 4.7 |
| Supplementary Fig. 8 | HeLa, ActD | mouse α-SC35 + 2ry α-mouse-P1 | P1 | 10 (35%) | 150 | 6,000 | 3.6 |
| Supplementary Fig. 8 | HeLa, ActD | mouse α-TOM20 + Nb α-mouse-R1 | R1 | 10 (35%) | 150 | 6,000 | 4.7 |
| **tkPAINT-only NCL-rim-frequency scoring (not EM-rePAINT correlative)** |  |  |  |  |  |  |  |
| Supplementary Fig. 9 | HeLa, ActD (n=6 datasets) | rabbit α-NCL + Nb α-rabbit-R2; pre-incubated, 1:2.5 each | R2 | 12 (45%) | 150 | 6,000 | 2.9 ± 0.1 (4 of 6 converged) |
| **Relative NPM1 density (Fig. 3l)** |  |  |  |  |  |  |  |
| Fig. 3l | HeLa, untreated (n=2 datasets) | mouse α-NPM1 + Nb α-mouse-R4 | R4 | 12 (45%) | 150 | 6,000 | 3.0 ± 0.9 |
| Fig. 3l | HeLa, ActD (n=2 datasets) | mouse α-NPM1 + Nb α-mouse-R4 | R4 | 12 (45%) | 150 | 6,000 | 2.8 ± 1.1 |

**Supplementary Table 5.** TEM acquisition parameters.

| **Figure** | **Sample** | **Target** | **Landmarks (n)** | **Magnification (×)** | **Pixel size (nm)** | **Post-stained** |
|---|---|---|---|---|---|---|
| Fig. 1b-c; Supplementary Figs. 2, 4a | HeLa, untreated, cell 1 | TOM20, LAMP1 | 23 | 2,900 | 6.66 | no |
| Fig. 1c; Supplementary Fig. 4b | HeLa, untreated, cell 2 | TOM20, LAMP1 | 21 | 2,900 | 6.66 | no |
| Fig. 1c; Supplementary Fig. 4c | HeLa, untreated, cell 3 | TOM20, LAMP1 | 23 | 2,900 | 6.66 | no |
| Fig. 1c; Supplementary Fig. 4d | HeLa, untreated, cell 4 | TOM20, LAMP1 | 22 | 2,900 | 6.66 | no |
| Fig. 1c; Supplementary Fig. 4e | HeLa, untreated, cell 5 | TOM20, LAMP1 | 23 | 2,900 | 6.66 | no |
| Fig. 1c; Supplementary Figs. 4f, 5a | HeLa, untreated, cell 6 | TOM20, LAMP1 | 24 | 2,900 | 6.66 | no |
| Fig. 1c; Supplementary Fig. 4g | HeLa, untreated, cell 7 | TOM20, LAMP1 | 25 | 2,900 | 6.66 | no |
| Supplementary Fig. 2e | HeLa, untreated, cell 1 (zoom, aligned to the row-1 registration) | TOM20 | — | 9,300 | 2.08 | no |
| Fig. 1d-e | HeLa, untreated, after tkPAINT, field 1 | — | — | 13,000 | 1.49 | no |
| Fig. 1e | HeLa, untreated, after tkPAINT, field 2 | — | — | 11,000 | 1.76 | no |
| Fig. 1d-e | HeLa, untreated, without tkPAINT, field 1 | — | — | 13,000 | 1.49 | no |
| Fig. 1e | HeLa, untreated, without tkPAINT, field 2 | — | — | 11,000 | 1.76 | no |
| Fig. 2a | HeLa, untreated, grid 2 | — | — | 6,800 | 2.84 | no |
| Fig. 2a | HeLa, untreated, grid 2 | — | — | 6,800 | 2.84 | yes |
| Fig. 2c-d | HeLa, untreated, cell 6 (zoom, IG diameter) | SC35 | — | 11,000 | 1.76 | yes |
| Fig. 3f | HeLa, untreated, cell 5 | NPM1 | 6 | 13,000 | 1.49 | yes |
| Fig. 4c | HeLa, untreated, cell 6 | NPM1, FBL, NCL | 4 | 11,000 | 1.76 | yes |
| Fig. 4g | HeLa, ActD, cell 2 | NCL | 8 | 11,000 | 1.76 | yes |
| Fig. 3k | HeLa, ActD, cell 3 | NPM1 | 7 | 11,000 | 1.76 | yes |
| Fig. 4d | HeLa, ActD, cell 1 | NPM1, FBL, NCL | 7 | 11,000 | 1.76 | yes |
| Fig. 2c; Supplementary 6a | HeLa, untreated, cell 6 | SC35 | 7 | 4,800 | 4.03 | yes |
| Supplementary Fig. 6b | HeLa, untreated, cell 16 | SC35 | 7 | 6,800 | 2.84 | yes |
| Supplementary Fig. 6c | HeLa, untreated, cell 7 | SC35 | 4 | 4,800 | 4.03 | yes |
| Supplementary Fig. 8 | HeLa, ActD, cell 3 | NPM1, FBL, NCL, SC35, TOM20 | 15 | 2,900 | 6.66 | yes |
| Supplementary Fig. 9 | HeLa, ActD, cell 12 | NCL | 5 | 2,900 | 6.66 | yes |
| Supplementary Fig. 9 | HeLa, ActD, cell 6 | NCL | 6 | 1,900 | 10.17 | yes |

**Supplementary Table 6.** Antibodies and nanobodies.

| **Antibody** | **Host, type** | **Supplier** | **Cat. no.** | **Use (dilution)** | **Figures** |
|---|---|---|---|---|---|
| ***Primary antibodies*** |  |  |  |  |  |
| anti-TOM20 | mouse | Abcam | ab56783 | tkPAINT (1:5–1:10) | Fig. 1b; Supplementary Figs. 2, 3f, 4, 5, 8 |
| anti-LAMP1 | rabbit, clone D2D11 | Cell Signaling Technology | 9091 | tkPAINT (1:5–1:10) | Fig. 1b; Supplementary Figs. 2, 4, 5 |
| anti-SC35 | mouse | Abcam | ab11826 | tkPAINT (1:5–1:10) | Fig. 2b-d; Supplementary Figs. 6, 8 |
| anti-RNA Pol II S5p | rabbit | Abcam | ab5131 | tkPAINT (1:5–1:10) | Fig. 2b |
| anti-nucleolin (NCL) | rabbit | Abcam | ab22758 | tkPAINT; pre-incubated with Nb α-rabbit-R2 (1:2.5 each) | Fig. 4a-f, h; Supplementary Figs. 8, 9 |
| anti-fibrillarin (FBL) | rabbit, clone C13C3 | Cell Signaling Technology | 2639 | tkPAINT (1:5–1:10); IF (1:200) | Fig. 4a-f, h; Supplementary Figs. 7-9 |
| anti-NPM1 | mouse, clone FC-61991 | Thermo Fisher Scientific | 32-5200 | tkPAINT (1:5–1:10); IF (1:200) | Fig. 3c-f, j, k; Fig. 4a-f, h; Supplementary Figs. 7-9 |
| ***Secondary antibodies*** |  |  |  |  |  |
| goat anti-mouse IgG, unconjugated; DNA-conjugated in-house (docking strand P1) | goat | Jackson ImmunoResearch | 115-005-003 | tkPAINT secondary for TOM20 and SC35 | Fig. 1b, 2b; Supplementary Fig. 2-5, 8 |
| donkey anti-rabbit IgG (H+L), unconjugated; DNA-conjugated in-house (docking strands Pm2, P3) | donkey | Jackson ImmunoResearch | 711-005-152 | tkPAINT secondary for LAMP1 and Pol II S5p | Fig. 1b-c, 2b; Supplementary Fig. 2, 4, 5 |
| goat anti-rabbit IgG, Alexa Fluor 647 | goat | Thermo Fisher Scientific | A21245 | IF (1:1000) | Supplementary Fig. 7 |
| goat anti-mouse IgG, Alexa Fluor 568 | goat | Thermo Fisher Scientific | A11031 | IF (1:1000) | Supplementary Fig. 7 |
| ***Nanobodies and blocking reagent*** |  |  |  |  |  |
| Secondary nanobodies α-mouse and α-rabbit with docking strands; Massive-sdAB 4-plex kit | single-domain rabbit or mouse | Massive Photonics | 1313 | tkPAINT (1:5–1:10) | Fig. 2c-d; 3e-f, k; 4a-f, h; Supplementary Figs. 8, 9 |
| Rabbit IgG multiplexing blocker | — | NanoTag Biotechnologies | K0202-50 | Blocking after NCL–nanobody pre-incubation (5 min) | Fig. 4a-f, h; Supplementary Figs. 8, 9 |

**Supplementary Table 7.** DNA-PAINT docking and imager strand sequences.

| **Name** | **Docking strand (5′→3′)** | **Imager (5′→3′)** | **Dye** | **Ref.** |
|---|---|---|---|---|
| **R1** | TT TCCTCCTCCTCCTCCTCCTCC | AGGAGGA | Cy3B | Strauss & Jungmann, 2020 |
| **R2** | TT ACCACCACCACCACCACCACC | TGGTGGT | Cy3B | Strauss & Jungmann, 2020 |
| **R3** | TT CTCTCTCTCTCTCT | GAGAGAG | Cy3B | Strauss & Jungmann, 2020 |
| **R4** | TT ACACACACACACACACA | TGTGTGT | Cy3B | Strauss & Jungmann, 2020 |
| **Pm2** | 10×(CTC): CTCCTCCTCCTCCTCCTCCTCCTCCTCCTC | GAGGAGGA | Cy3B | Stein et al., 2019 |
| **P1** | TT ATACATCTA | CTAGATGTAT | Cy3B | Jungmann et al., 2014 |
| **P3** | TT TCTTCATTA | GTAATGAAGA | Cy3B | Jungmann et al., 2014 |

**Supplementary Table 8.** Registration of the cells used for the accuracy analysis (Fig. 1c). ε is the per-cell median over the shared landmark region; TRE entries are per-cell mean ± s.d. across LAMP1 landmarks. Hull coverage refers to the TOM20 landmark convex hull as a percentage of the registered image region; anisotropic scaling is the ratio of principal scale factors.

| **Cell** | **TOM20 landmarks (n)** | **LAMP1 landmarks (n)** | **ε (nm)** | **ε region (µm<sup>2</sup>)** | **LAMP1 TRE (nm)** | **Hull coverage (%)** | **Anisotropic scaling** | **TOM20 leave-half-out (nm)** |
|---|---|---|---|---|---|---|---|---|
| 1 | 23 | 6 | 20 | 56 | 40 ± 10 | 24 | 1.17 | 45 |
| 2 | 21 | 7 | 18 | 69 | 80 ± 45 | 37 | 1.14 | 58 |
| 3 | 23 | 8 | 32 | 78 | 78 ± 41 | 24 | 1.13 | 86 |
| 4 | 22 | 5 | 36 | 39 | 71 ± 56 | 30 | 1.16 | 97 |
| 5 | 23 | 5 | 54 | 78 | 102 ± 44 | 29 | 1.18 | 69 |
| 6 | 24 | 10 | 24 | 32 | 68 ± 60 | 44 | 1.17 | 61 |
| 7 | 25 | 7 | 31 | 87 | 79 ± 24 | 35 | 1.13 | 103 |
| **Mean ± s.d.** | **23.0 ± 1.3** | **6.9 ± 1.8** | **31 ± 12** | **63 ± 21** | **74 ± 19** | **32 ± 7** | **1.15 ± 0.02** | **74 ± 22** |

